# Distinct Roles of AKT1 and AKT2 in Liver Tumorigenesis Driven by PTEN loss

**DOI:** 10.64898/2026.12.07.771788

**Authors:** Ielyzaveta Slarve, Qi Tang, Mario Alba, Ajay Bharadwaj, Yining Ding, Yushan Wang, Zifei Xu, Yiwei Gu, Guo Zhang, Diala Alhousari, Brittney Hua, Wilson Lee, Aidan Chen, Meghan Forsythe, Pareesha Harish, Jihyeon Lee, Simion Kreimer, Lina He, Shefali Chopra, Gary Kanel, Shelly C. Lu, Jennifer Van Eyk, Bangyan L. Stiles

**Affiliations:** Pharmacology and Pharmaceutical Sciences, Mann School of Pharmacy, University of Southern California, Los Angeles, CA, 90033, USA; Medicine, Cedars-Sinai Medical Center, 8700 Beverly Blvd, Los Angeles, CA, 90048, USA; Biomedical Sciences, Cedars Sinai Medical Center, 8700 Beverly Blvd, Los Angeles, CA, 90048, USA; Department of Pathology, Keck School of Medicine, University of Southern California, Los Angeles, CA, 90033, USA; Karsh Division of Gastroenterology and Hepatology, Cedars-Sinai Medical Center, Los Angeles, CA

## Abstract

Clinical targeting of PI3K/AKT/mTOR signaling in liver cancer is limited by on-target toxicities and an incomplete understanding of individual PI3K and AKT isoform functions. In mice with liver-specific *Pten* deletion (*Pten^loxP/loxP^*; *Alb-Cre^+/-^*; LiPten), which progress from steatosis to combined hepatocellular carcinoma (HCC) and intrahepatic cholangiocarcinoma (iCCA), AKT2 loss (*Pten^loxP/loxP^*; *Akt2^loxP/^*^loxP^; Alb*-Cre^+/-^*; LiPtenA2) blocked steatosis and tumor development but induced polycystic liver disease, whereas AKT1 loss (*Pten^loxP/loxP^*; *Akt1^loxP/loxP^*; *Alb-Cre^+/-^*; LiPtenA1) abrogated iCCA while sparing HCC. On the other hand, AKT1 loss arrested bile duct ectasia under steatotic and cholestatic liver injury while AKT2 is dispensable in this process. Consistent with their divergent roles on tumorigenesis, AKT2 loss had a greater impact than AKT1 loss on *Pten*-deficient liver proteome and phosphoproteome. Deletion of each isoform produced divergent kinase profiles, implicating acidophilic kinase activity in LiPtenA1 and proline-directed kinase activity in LiPtenA2 livers. Furthermore, phosphorylation of basophilic R-x-x-S/T substrates depended more on AKT2 than AKT1 in LiPten livers. Combined deletion of both isoforms accelerated tumorigenesis in *Pten*-deficient but not *Pten*-intact livers. Together, this work provides insight into hepatic AKT isoform-specific functions with implications for isoform-directed targeting in liver cancer.

## Introduction

Liver cancer is the third most common cause of cancer-related mortality worldwide^1^. The phosphatidylinositol 3-kinase (PI3K)/AKT signaling is a key mediator of proliferation, growth, survival, and metabolism, and is one of the most aberrantly activated pathways in cancer^2,3^. The PI3K/AKT signaling is antagonized via the phosphatase and tensin homologue deleted on chromosome 10 (PTEN), a tumor suppressor underexpressed in over 40% of human liver cancers^4–6^. Previously, our group showed that liver-specific deletion of *Pten* (*Pten^loxP/loxP^*; *Alb-Cre^+/-^*; LiPten) in mice results in gradual progression of liver disease from steatohepatitis to cirrhosis to liver tumors^7–13^. Lack of PTEN leads to constitutive activation of the serine/threonine kinase AKT, a major downstream effector of PI3K, which exists as three isoforms (AKT1-3). Despite being encoded by separate genes^14–16^, the isoforms share similar protein structure, with the highest degree of amino acid sequence homology observed in the kinase domain (87-90% identical), followed by the N-terminal pleckstrin homology (PH) domain (76-84%), C-terminal domain containing the regulatory hydrophobic motif (66-76%), and the linker connecting the PH and kinase domains (17-46%)^17^.

Murine studies with germline deletions of a single *Akt* isoform revealed unique functions of AKT1-3 in normal physiology. Mice lacking *Akt1* experience partial neonatal lethality, with surviving animals being smaller than controls and more susceptible to genotoxic stress, highlighting the importance of AKT1 in growth and survival^18–20^. In contrast, *Akt2* loss leads to elevated insulin and blood glucose levels, suggesting the importance of AKT2 for glucose homeostasis^21,22^. AKT3 is implicated in brain development as animals lacking the isoform display reduced brain size^23,24^. Such non-redundant functions of AKT isoforms could be, in part, explained by unique tissue expression patterns: in mice, AKT1 is ubiquitously expressed^25^, while AKT2 is enriched in insulin-sensitive tissues (*e.g.,* liver, muscle, and adipose tissue)^26^, with AKT3 predominantly present in the brain and testes^27^. However, functional overlap between the isoforms is observed as combined germline deletion of *Akt1* and *Akt2* is neonatal lethal^28^; whereas deletion of both *Akt1* and *Akt3* is embryonic lethal^29^; and *Akt2^-/-^;Akt3^-/-^* mice are viable but smaller than the control littermates^27^.

While AKT1 and AKT2 are the predominant AKT isoforms expressed in the liver (Fig. S1A), the unique contributions of each isoform to liver disease development driven are still unclear. Here, we developed mouse models and performed histological and integrated proteomic and phosphoproteomic characterization of AKT1 and AKT2 loss in *Pten*-deficient murine livers at preneoplastic steatotic (6 months) and neoplastic (12 months) stages (Fig. 1). Livers from *Pten*-intact *Akt1*-deficient (*Akt1^loxP/loxP^*; *Cre-Alb^+/-^*; LiA1) and *Akt2*-deficient (*Akt2^loxP/loxP^*; *Cre-Alb^+/-^*; LiA2) mice were also analyzed for effects of isoform-specific loss on hepatic homeostasis under restricted PI3K/AKT signaling. Our findings revealed that at the 6-month-old preneoplastic stage, loss of AKT2 abrogated steatosis in LiPten livers, while LiPtenA1 livers contained more lipids and increased levels of liver injury. Unlike our previous findings that AKT2 loss attenuated combined HCC-iCCA development in LiPten mice^8^, 12-month-old LiPtenA1 mice developed liver tumors. Histological analysis of LiPtenA1 livers revealed that *Akt1* deletion in LiPten livers switched the tumor phenotype from iCCA-HCC to predominantly HCC and restricted bile duct ectasia. Unlike LiPten and LiPtenA2 animals, LiPtenA1 mice were also protected from bile duct ectasia and hepatomegaly in a cholestatic liver injury model, highlighting a critical role for AKT1 in cholangiocyte compartment.

**Figure 1.**
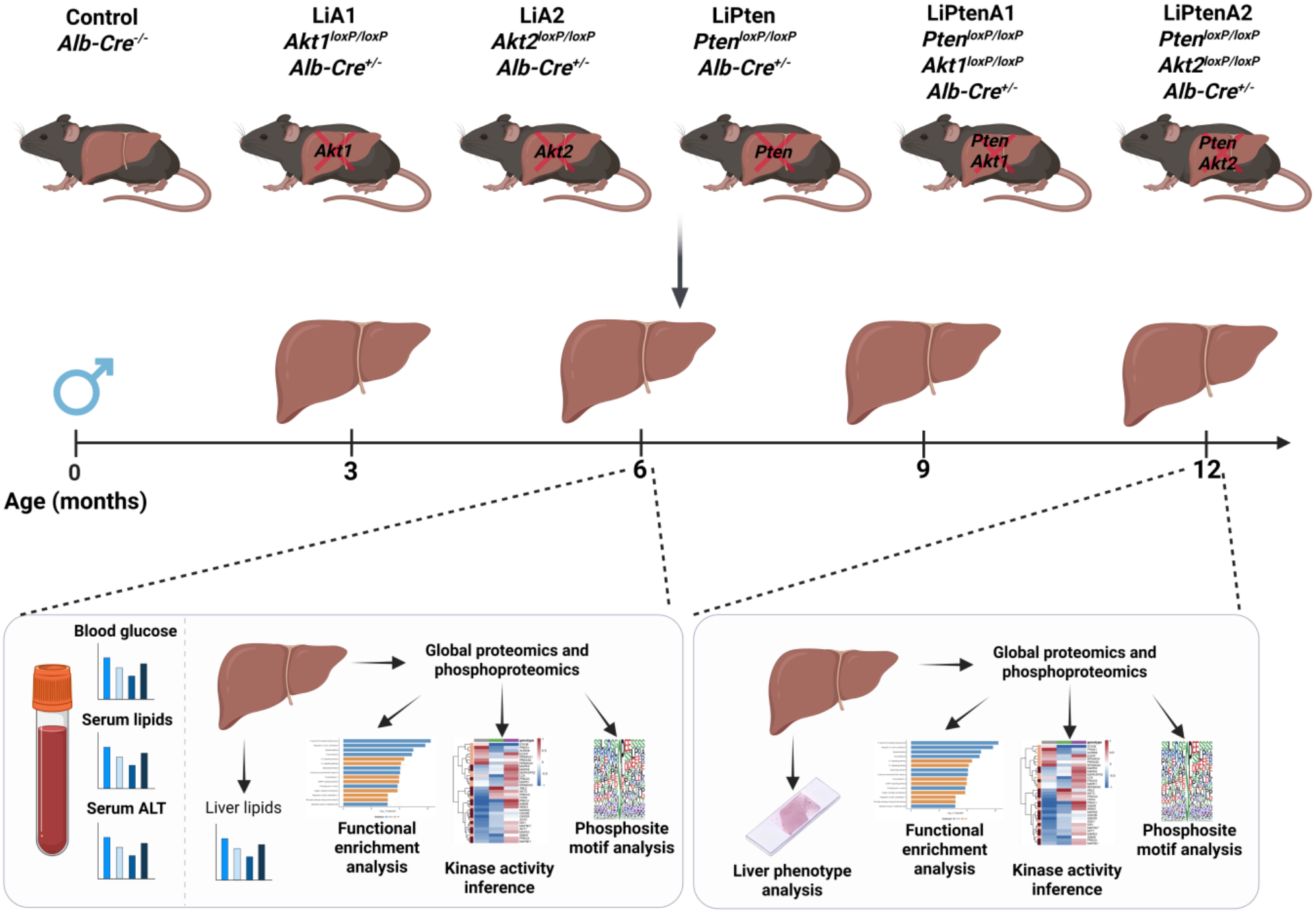
Characterization of AKT1 and AKT2 roles in *Pten*-deficient and *Pten*-intact murine livers. Schematic illustration of mouse models and study methodology. Liver-specific deletion of *loxP*-flanked *Akt1*, *Akt2*, or *Pten* were achieved via *Alb-Cre* recombinase system. Control, *Alb-Cre^-/-^*. LiA1, *Akt1^loxP/loxP^*; *Alb-Cre^+/-^*. LiA2, *Akt2^loxP/loxP^*; *Alb-Cre^+/-^*. LiPten, *Pten^loxP/loxP^*; *Alb-Cre^+/-^*. LiPtenA1, *Pten^loxP/loP^*; *Akt1^loxP/loxP^*, *Alb-Cre^+/-^*. LiPtenA2, *Pten^loxP/loxP^*; *Akt2^loxP/loxP^*; *Alb-Cre^+/-^*. Created in BioRender. Slarve, I. (2026) https://BioRender.com/lraiw7d

We also show that PTEN loss-dependent rewiring of hepatic proteome is predominantly driven by AKT2, loss of which suppressed tumor-associated programs, including proliferation, extracellular matrix remodeling, and acute-phase response, while restoring well-differentiated hepatocyte proteome enriched for amino acid metabolism and detoxification. While AKT1 loss produced a smaller effect on LiPten proteome than AKT2 loss, LiPtenA1 livers broadly induced expression of proteins associated with mitochondrial biogenesis and oxidative phosphorylation. Isoform-specific AKT loss in LiPten livers also produced distinct phosphorylation landscapes, implicating acidophilic kinase activity in LiPtenA1 vs. proline-directed kinase activity in LiPtenA2 livers. Furthermore, following *Pten* loss, phosphorylation levels of substrates containing basophilic motifs (R-x-x-S/T) generally depended more on AKT2 than AKT1.

Interestingly, compared to control mice, combined deletion of AKT1 and AKT2 in PTEN-intact livers (LiA1A2) did not affect blood glucose or liver cellular architecture and size. In contrast, deletion of both isoforms in LiPten mice (LiPtenA1A2) induced accelerated development of HCC, mirroring lack of clinical success for pan-AKT inhibition in HCC and biliary cancers^30,31^. Together, our findings indicate unique roles of AKT1 and AKT2 in liver tumorigenesis driven by PTEN deficiency and provide a foundation for the development of isoform-specific inhibitors.

## Materials and Methods

### 1. Animals

All animals were of C57BL/6 background. Mice with liver-specific *Pten* loss (*Pten^loxP/loxP^*; *Alb-Cre^+/-^*; LiPten) were crossed with *Akt1^loxP/loxP^*; *Alb-Cre^+/-^* (LiA1) or *Akt2^loxP/loxP^*; *Alb-Cre^+/-^* (LiA2) animals to generate *Pten^loxP/loxP^*; *Akt1^loxP/loxP^*; *Alb-Cre^+/-^* (LiPtenA1) or *Pten^loxP/loxP^*; *Akt2^loxP/loxP^*; *Alb-Cre^+/-^* (LiPtenA2) mice, respectively. The mice were further crossed to generate LiA1A2 (*Akt1^loxP/loxP^*; *Akt2^loxP/loxP^*; *Alb-Cre^+/-^*) and LiPtenA1A2 (*Pten^loxP/loxP^*; *Akt1^loxP/loxP^*; *Akt2^loxP/loxP^*; *Alb-Cre^+/-^*) animals. Control animals were *Alb-Cre^-/-^*. 6- and 12-month-old male mice were used for all experiments. All animals were maintained on food and water *ad libitum* and housed in a temperature, humidity, and light-controlled environment. For cholestatic injury model, 12-week-old control, LiPten, LiPtenA1, and LiPtenA2 animals were maintained on 3,5-diethoxycarbonyl-1,4-dihydrocollidine (DDC, 0.05% w/w) diet *ad libitum* for 12 weeks. All experimental procedures were approved by the Institutional Animal Care and Use Committee at the University of Southern California and performed in accordance with relevant guidelines and regulations.

### 2. Triglyceride and cholesterol analysis

Flash frozen liver tissues were used for lipid extraction. 60-90 mg of liver tissue was homogenized in 2 mL of chloroform/methanol (2/1, v/v), centrifuged, and 1 mL of supernatant was combined 0.2 mL of sodium chloride (0.9% w/v). Following centrifugation, 0.5 mL of lower phase was dried under nitrogen gas and resuspended in 0.6 mL of Triton X-100/methanol/tert-butanol (1/1/3, v/v/v). Lipid extracts from livers were used to quantify triglyceride and cholesterol levels following the manufacturer’s protocol (FUJIFILM Wako Pure #632-50991 and #635-50981). Serum cholesterol and triglyceride levels were quantified using ThermoDMA #2340-200 and Wako #290-63701, respectively, following the manufacturer’s instructions.

### 3. Serum glucose and ALT measurements

Mice were fasted for 16 hours prior to glucose and ALT measurements. Blood was collected from the tail vein and applied directly to test strips, and glucose levels were measured using a glucometer (Abbot Freestyle Lite blood glucose test strips and glucometer). Serum was assayed for ALT levels using Liquid ALT (SGPT) Reagent Set (Pointe Scientific #23-666-087) according to manufacturer’s instructions.

### 4. Immunopathology

Mouse livers were perfused with cold phosphate buffered saline (PBS) and flash frozen in liquid nitrogen or collected in zinc formalin. Zinc formalin fixed and paraffin embedded 5 μm liver sections were subjected to hematoxylin and eosin (H&E) staining or immunohistochemical (IHC) analysis. For IHC, the following antibodies were used: ARG1 (1:100, CST #93668), CK19 (1:100, Invitrogen #MA5-31977), PCNA (1:500, CST #2586), GS (1:500, Novus Biologicals #NB110-41404), and p-AKT S473 (1:50, CST #4060).

### 5. Immunoblotting

Lysis buffer (12 mM N-lauroylsarcosine sodium, 0.5% (w/v) sodium deoxycholate, 50 mM triethylammonium bicarbonate) supplemented with 1X protease and phosphatase inhibitor cocktail (Thermo Fisher Scientific #78440) and 1 M microcystin-LR (Cayman Chemical #10007188) was used to isolate proteins from hepatocytes or liver tissues. Protein lysates were subjected to sodium dodecyl sulfate polyacrylamide gel electrophoresis and transferred to nitrocellulose membranes (Bio-Rad #1620177). Blots were probed with the following antibodies: AKT1 (CST #2938), AKT2 (CST #3063), pan-AKT (CST #4691), p-AKT S472/473/474 (CST #4060), p-AKT T305/308/309, p-AKT1 S473 (CST #9018), p-AKT2 S474 (CST #8599), PTEN (CST #9188), and β-actin (Proteintech #66009-1-Ig).

### 6. Cell-based assays

Immortalized hepatocyte cell lines were established from wild-type control, *Akt1^-/-^*, and *Akt2^-/-^* livers^11^. Cells were cultured in hepatocyte medium containing Dulbecco’s Modified Eagle Medium (DMEM; Corning #10-013) supplemented with 10% fetal bovine serum (Neuromics #FBS007), 5 μg/ml insulin (Thermo Fisher Scientific #1258014) and 10 ng/ml epidermal growth factor (EGF, Sigma-Aldrich #E4127) and maintained in a humidified 37°C incubator with 5% CO_2._ For proliferation assessment, cells were seeded in 12-well plates (2.5 x 10^4^ cells/well) containing hepatocyte medium with or without sorafenib and assessed for cell viability with hemacytometer counting, or seeded in 96-well plates (2 x 10^4^ cells/well) and assessed for viability 16 hours post-seeding with MTT assay (Invitrogen #M6496) according to manufacturer’s instructions. For sphere formation assay, cells were plated in ultra-low-attachment 24-well plates (2.5 x 10^4^ cells/well) containing DMEM-F-12 (Corning #10-090-CV). Following incubation for 48 hours, photographs were taken to quantity formed spheres (>100 μm).

### 7. Proteomics and phosphoproteomics

#### 7.1. Sample Preparation

##### SP3 cleanup and digestion

Samples were processed in 96-well plates on a Biomek i7 automated workstation (Beckman Coulter). For each sample, 200 µg of protein in 40 µL of lysis buffer (2% SDS, 50 mM Tris-HCl, pH 8.0) was reduced with 40 mM dithiothreitol (60 °C, 30 min) and alkylated with 67 mM iodoacetamide (room temperature, 15 min, dark). Proteins were cleaned up by single-pot, solid-phase-enhanced sample preparation (SP3)^32^. Proteins were bound to silica magnetic beads (G-Biosciences; 10:1 bead-to-protein ratio) in ∼55% acetonitrile for 18 min, then washed twice with 80% ethanol and twice with 100% acetonitrile. On-bead digestion was performed overnight at 37 °C with sequencing-grade modified trypsin (Promega; 1:50 enzyme-to-protein) in 50 mM Tris-HCl, pH 8.0, with 10 mM CaCl₂. The digest was collected, and the beads were incubated with a second, equal amount of trypsin for 30 min at 37 °C (1:25 enzyme-to-protein in total). The two digests were pooled (100 µL per sample). For global proteome analysis, 5 µL of the pooled digest was diluted in 30 µL of 0.1% formic acid.

##### Phosphopeptide enrichment

Phosphopeptides were enriched on the same workstation by zirconium(IV) immobilized metal affinity chromatography (Zr-IMAC) using MagReSyn Zr-IMAC HP magnetic microparticles (ReSyn Biosciences)^33^. For each sample, 40 µL of bead suspension was equilibrated twice with 200 µL of binding buffer (0.4 M glycolic acid, 80% acetonitrile, 5% trifluoroacetic acid). A 60 µL aliquot of the pooled digest (60% of each sample, nominally 120 µg of peptides) was mixed with 500 µL of binding buffer and incubated with the beads for 60 min with shaking at 1,100 rpm. Beads were washed twice each with 200 µL of binding buffer, 80% acetonitrile with 1% trifluoroacetic acid, and 20% acetonitrile with 0.1% trifluoroacetic acid (2 min per wash). Phosphopeptides were eluted twice with 50 µL of ammonium hydroxide (7% v/v concentrated ammonium hydroxide in water; 10 min per elution), and the pooled eluates were acidified with 10% formic acid. Eluates were dried by vacuum centrifugation and resuspended in 40 µL of 0.1% formic acid.

#### 7.2. LC-MS/MS acquisition and database search

##### LC-MS/MS acquisition

Peptides were separated on a Vanquish Neo UHPLC system (Thermo Fisher Scientific) in trap-and-elute mode. Peptides were trapped on a 170 nL EXP2 trap cartridge (Optimize Technologies) and separated on a PepSep analytical column (15 cm × 150 µm, 1.5 µm C18; Bruker) at 1.2 µL/min over a 30-min gradient of 4–35% buffer B (80% acetonitrile, 0.1% formic acid). Data were acquired on an Orbitrap Astral mass spectrometer (Thermo Fisher Scientific) in data-independent acquisition (DIA) mode. Each cycle comprised one MS1 scan (240,000 resolution, m/z 360–1200) followed by 3 m/z isolation windows spanning m/z 380–980, with fragment spectra recorded on the Astral analyzer (2.7 ms maximum injection time, 200% AGC target).

##### Database search

Global and phospho-enriched raw files were searched separately in DIA-NN 2.3.2^34^ using the library-free infinDIA workflow, in which spectra and retention times were predicted in silico from the *Mus musculus* UniProtKB/Swiss-Prot reviewed proteome. Searches used trypsin specificity with up to two missed cleavages, peptide lengths of 7–30 residues, carbamidomethylation of cysteine as a fixed modification, and methionine oxidation and N-terminal methionine excision as variable modifications. For phospho-enriched samples, phosphorylation of serine, threonine, and tyrosine was also included as a variable modification. Precursors and protein groups were filtered at 1% FDR, and quantification was performed with QuantUMS with match-between-runs enabled. For the phosphoproteome, only phosphosites with a localization probability of at least 0.90 were retained.

#### 7.3. Data Analysis

##### Data processing and quality control

Protein-group and phosphosite intensities were log2-transformed, and zero values were treated as missing. Data quality was assessed from identification counts, missingness, intensity distributions, coefficients of variation, and principal component analysis (PCA). Two samples (one control 12M and one LiPtenA1 12M replicate) were excluded for low identification depth, leaving 66 samples for downstream analysis.

To separate changes in phosphorylation from changes in protein abundance, each phosphosite was matched to its parent protein in the global dataset. A protein-normalized phosphosite value was calculated as log2(phosphosite) − log2(protein). Proteins were retained if quantified in at least 70% of replicates in at least one genotype–timepoint group, and phosphosites if quantified in at least 50%. Remaining missing values were imputed with a left-censored, down-shifted approach that treats them as low-abundance signals. For phosphosites, imputation was applied to the protein-normalized values rather than to raw intensities.

##### Differential analysis

Differential abundance was tested with linear models and empirical Bayes moderation in limma^35^, using a cell-means design with one group per genotype–timepoint combination. Contrasts compared each genotype with wild type at each timepoint, 12 with 6 months within each genotype, and AKT1- or AKT2-deficient *Pten*-deleted livers (LiPtenA1, LiPtenA2) with LiPten at each timepoint to assess isoform-specific dependence. P-values were adjusted by the Benjamini–Hochberg method. Proteins and phosphosites with FDR < 0.05 and |log2 fold change| ≥ [0.5] were considered significant. Functional enrichment of significant proteins and phosphoproteins against GO Biological Process, KEGG, and WikiPathways was performed with gprofiler2^36^ (FDR < 0.05).

##### Kinase activity inference

Kinase activities were estimated with PhosR^37^. Protein-normalized phosphosite values were standardized, and kinase–substrate scores were computed from curated mouse kinase–substrate annotations in PhosphoSitePlus^38^ combined with motif matching on ±7-residue flanking sequences. Differences in kinase activity between groups were tested with limma using the same design and contrasts.

##### AKT isoform motif analysis

To identify sequence features that distinguish LiPtena1- from LiPtenA2-dependent phosphorylation, each phosphosite in the LiPten background was scored for its retention of phosphorylation in the absence of AKT1 (LiPtenA1) or AKT2 (LiPtenA2), relative to LiPten. Sites in the top quartile for one isoform were compared with sites retained similarly by both isoforms. Position-specific amino acid enrichment was assessed with iceLogo^39^ and Fisher’s exact tests (Benjamini–Hochberg corrected), with serine and threonine sites analyzed separately. GO Cellular Component enrichment of isoform-dependent phosphoproteins used the measured phosphoproteome as the background.

##### LiPtenA1A2 cohort and integration

Livers from hepatocyte-specific *Pten*/*Akt1*/*Akt2* triple-knockout (LiPtenA1A2) mice at 6 months (n = [5]) were processed and acquired in a second batch, using the same sample preparation, enrichment, and LC-MS/MS methods described above. To link the two batches, the original lysates from five LiPten 6M animals in the first cohort were re-acquired alongside the LiPtenA1A2 samples as bridging samples. Raw files from both batches were searched together in DIA-NN 2.3.2, one search for the global and one for the phospho-enriched runs, using identical settings and a single predicted library so that all runs were quantified consistently. Data were then processed as described above (one LiPtenA1A2 6M sample was excluded as pathology indicated biased sampling of only tumor tissue with no interface).

For global proteins, both batches were modeled together in limma with a group-means design and a batch term (∼0 + group + batch). Because each bridging animal was measured once per batch, the correlation between its paired runs was estimated with limma’s duplicateCorrelation function and included in the fit, so that repeat measurements were not counted as independent animals. This approach assumes the batch effect is the same for all genotypes, since only LiPten was measured in both batches. Phosphosites were integrated at the contrast level: LiPtenA1A2 was compared with LiPten within the second batch, and the resulting effects were interpreted alongside the first-cohort contrasts relative to LiPten.

### 8. Statistical analysis

With exception of proteomic and phosphoproteomic analyses described above, all statistical analyses were performed with the GraphPad Prism 11 software (GraphPad, Inc.). Mann-Whitney test was used to compare two groups. Multigroup comparison was performed using Kruskal-Wallis test. Statistical significance was set to P ≤ 0.05. Data are presented as mean ± SEM.

## Results

### 1.1. PI3K/AKT pathway is activated in hepatobiliary cancers

Dysregulation of PI3K/AKT signaling is closely linked to cancer development and progression^3^. While activating mutations in AKT (*e.g.*, *E17K*) have been reported in some cancers, its aberrant activation can also occur due to gain-of-function mutations in *PIK3CA* (*e.g.*, E542, E545, H1047, and G1049) and RTKs (*e.g.*, FGFR2) or loss of PTEN activity^40^. Indeed, analysis of the mutational profile of AKT isoforms in hepatobiliary cancers of 5,892 patients revealed that 0.5% of samples contained *AKT1* mutations, of which *E17K* activating mutation affected 5 out of 5,892 patients (Fig. 2A, Fig. S1A top). Similarly, 0.8% of analyzed samples contained AKT2 mutations, and three cases of fusions (AKT2 intragenic and CHST8-AKT2) were detected (Fig. 2A; Fig. S1A middle). Mutation for *AKT3* (1.5%) is somewhat more frequent (Fig. 2A), though AKT3 expression is low in the liver (Fig. S1A bottom). Further analysis revealed that *PIK3CA* and *PTEN* were altered in 5% (270/5,892) and 3% (181/5892) of patients, respectively (Fig. 2A). Notably, alterations in PI3K/AKT pathway activating receptors, such as *ERBB2* and *FGFR2*, occurred in 4% (256/5,892) and 7% (432/5,892) of patients, respectively, with *KRAS* being altered in 10% (584/5,892) of patients (Fig. 2A). Thus, these data suggest that in hepatobiliary cancers, AKT activation is likely to occur due to under- or overactivity of its upstream regulators rather than through genetic alterations of the enzyme itself leading to its aberrant signaling.

**Figure 2.**
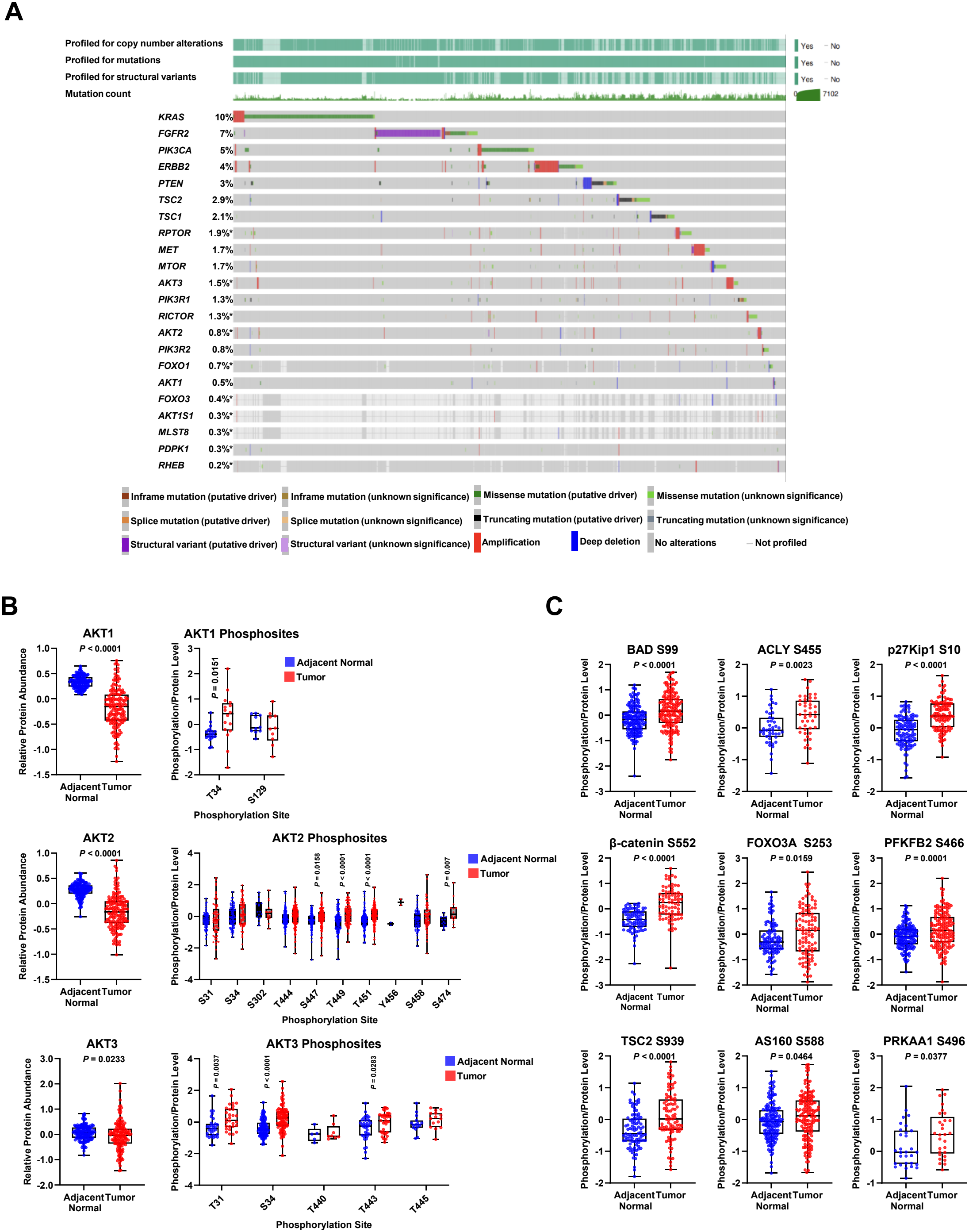
PI3K/AKT/mTOR pathway in human liver and biliary tract cancers. A. Mutation profile of selected members of the PI3K/AKT/mTOR pathway. Samples included in the analysis were obtained from 23 studies involving hepatobiliary cancers for a total of 6,044 samples from 5,892 patients. Plot modified from cBioPortal (cbioportal.org; accessed June 24, 2026). * indicates that not all samples were profiled for the selected gene. B. Relative protein abundance (left top, middle, and bottom) and normalized phosphorylation levels of serine, threonine, and tyrosine (right top, middle, and bottom) of AKT1, AKT2, and AKT3 in liver tumor vs. adjacent normal tissue. Plots modified from Cancer Proteogenomic Data Analysis Site (cprosite.ccr.cancer.gov; accessed June 16, 2026). C. Normalized phosphorylation levels of serine and threonine on canonical AKT substrates in liver tumor vs. adjacent normal tissue. Plots modified from Cancer Proteogenomic Data Analysis Site (cprosite.ccr.cancer.gov; accessed August 27, 2026).

Next, we analyzed AKT protein levels in liver cancer using the Proteomic Data Commons cProSite tool^41^. It revealed significantly lower expression of AKT isoforms in liver tumors vs. normal adjacent tissues (Fig. 2B left top, middle, bottom). Despite lower AKT protein levels, liver tumors displayed increased normalized levels of AKT phosphorylation at multiple residues, including T34 for AKT1 and S474 for AKT2 (Fig. 2B right top and middle). Notably, phosphorylation of T34 by PDK1 was shown to induce dissociation of activated AKT from plasma membrane^42^, while phosphorylation of S474 on AKT2 by mTORC2 is required for maximal AKT2 kinase activity^43^. Further analysis of the phosphoproteomic dataset from the liver cancer cohort supported AKT activation in liver tumor tissues based on elevated phosphorylation levels of canonical AKT substrates, including those with known roles in metabolism, survival, and proliferation (Fig. 2C). Thus, patient liver cancer data support activation of AKT in liver cancer.

### 1.2. Loss of hepatic *Akt2* but not *Akt1* alleviates steatosis in PTEN-deficient livers

In the present study, we utilized mouse models with liver-specific AKT1 or AKT2 loss in the context of PTEN loss (LiPten mice) to investigate the roles of these two AKTs in liver disease development. Immunoblotting of whole livers from 6-month-old male mice showed reduced PTEN, AKT1, and AKT2 protein levels in animals of respective genotypes (Fig. 3A). The residual expression of these proteins in the liver was most likely attributed to other cell types not targeted by the *Alb-Cre* system. No AKT3 was detected with immunoblotting in livers of any mouse groups (data not shown) as expected. Total AKT (AKT1, AKT2, and AKT3) levels were reduced following AKT2 loss in LiA2 and LiPtenA2 animals, supporting previous reports of AKT2 as the predominant isoform expressed in the liver (Fig. 3A). Diminished reduction of pan-AKT in LiA1 and LiPtenA1 animals are likely attributed to the lower abundance of AKT1 relative to AKT2 in the liver. As reported previously, LiPten mice displayed hyperphosphorylation of pan-AKT^9^ at serine 472/473/474 and threonine 305/308/309 (for AKT3, AKT1, and AKT2, respectively), indicating AKT activation. Decrease in phosphorylated AKT levels occurred with either AKT1 or AKT2 loss in LiPten mice, though more significant reduction was observed in LiPtenA2 mice, as shown previously in LiPten mice with whole-body *Akt2* deletion (Fig. 3A)^9^ . Furthermore, isoform-specific phosphorylation of AKT1 at Ser473 and AKT2 at Ser474 was ablated when AKT1 or AKT2 were deleted, respectively, in LiPtenA1 and LiPtenA2 animals (Fig. 3A). Thus, loss of AKT2 in LiPten livers had a greater effect on phosphorylated and total AKT levels, supporting AKT2 as the dominant AKT isoform in LiPten livers.

**Figure 3.**
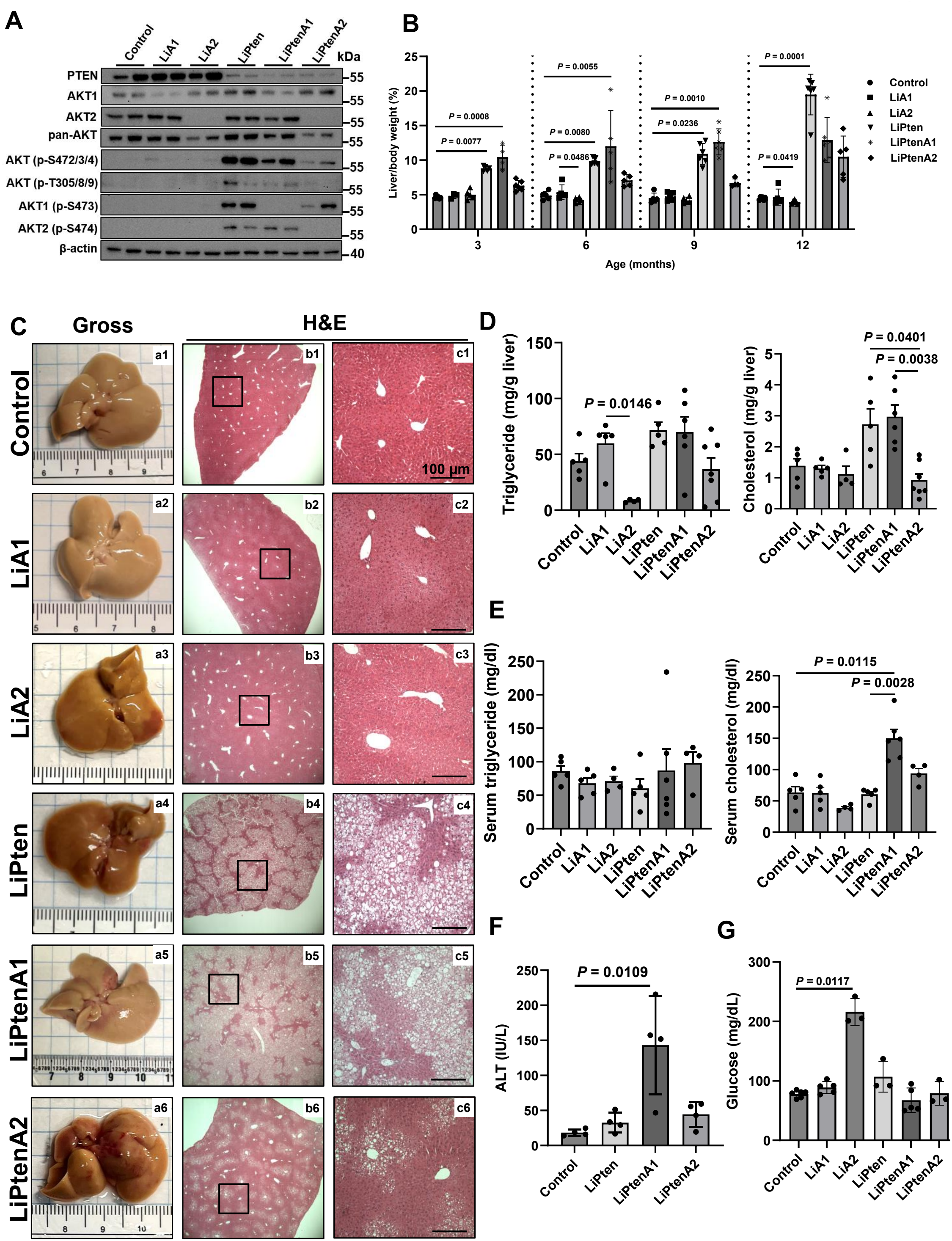
Loss of hepatic Akt2 but not Akt1 ameliorates steatosis in LiPten mice. A. Immunoblotting assessing protein levels of AKT1, AKT2, PTEN and phosphorylated AKT in whole livers of 6-month-old male mice. B. Liver weight normalized by body weight of male mice at 3, 6, 9, and 12 months of age. C. Gross images (a1-6) and H&E staining (b1-6, c1-6) of livers of 6-month-old male mice. Ruler increment, 1 mm; scale bar, 100 μm. D. Liver triglyceride (left) and cholesterol (right) levels in mice. E. Serum triglyceride (left) and cholesterol (right) levels in mice. F. Serum ALT levels in mice. G. Fasting blood glucose levels in mice.

Previously, our group and others reported that liver-specific *Pten* loss results in progressive hepatosteatosis^9,44,45^. Indeed, 6-month-old LiPten mice fed normal chow developed marked hepatomegaly, as evidenced by an age-dependent ∼2-4-fold increase in liver to body weight ratio compared to controls (Fig. 3B). Analysis of LiPten livers via H&E staining indicated predominantly microvesicular steatosis, either diffuse or affecting zone 2 and 3 hepatocytes (Fig. 3C a4-c4). LiPten mice also had 1.6- and 2-fold higher average liver triglyceride and cholesterol levels, respectively, than that of control animals (Fig. 3D). Supporting previous findings of AKT2 as the central regulator of hepatic lipogenesis^9^, we observed significantly decreased lipid droplet accumulation in livers of LiPtenA2 animals relative to LiPten mice (Fig 3. C a6-c6). Furthermore, *Akt2* deletion in *Pten*-intact livers, where the PI3K pathway is not aberrantly hyperactivated, also resulted in significant decrease of liver triglyceride levels (Fig. 3D). Notably, loss of *Akt2* in *Pten*-intact livers led to hyperglycemia, supporting previous reports for key role of AKT2 in glucose homeostasis^21^, while glucose levels returned to baseline in mice deficient for both hepatic *Akt2* and *Pten* (Fig. 3G). These results suggest that in the absence of AKT2, *Pten* deletion may induce other effectors, such as AKT1 or AKT3, to mediate blood clearance of glucose.

In contrast, hepatic deletion of *Akt1* in LiPten livers was unable to reverse *Pten*-loss induced steatosis. LiPtenA1 animals did not exhibit any liver to body weight ratio differences when compared to LiPten mice at any age (Fig. 3B). Furthermore, LiPtenA1 mice had significant lipid accumulation in the liver showing micro- and macrovesicular lipid droplets diffusely distributed or affecting zone 2 and 3 hepatocytes (Fig. 3C a5-c5). LiPtenA1 mice also had 2.5-fold higher serum cholesterol levels (Fig. 3D) and pronounced liver injury, as indicated by ∼3-fold higher alanine aminotransferase (ALT) levels relative to LiPten mice (Fig. 3F). Together, these results support AKT isoform specificity in modulating hepatosteatosis following PTEN loss and further establish AKT2 but not AKT1 as the driver of this phenotype^9^. Off note, LiA1 and LiA2 animals did not exhibit any differences in liver weight to body weight ratios at any timepoints analyzed (Fig. 3B), and macroscopic examination did not reveal any significant alterations in liver architecture or cellular composition (Fig. 3C a2-c2, a3-c3).

### 1.3. Hepatic loss of AKT1 in LiPten mice induced phenotypic switch from combined HCC-iCCA to predominantly HCC

LiPten mice were shown to develop liver tumors as early as 8 months of age, with 100% of mice bearing tumors by 12 months^7^. Since AKT1 has an established role in promoting survival and proliferation^19,28^, we investigated if loss of hyperactivated *Akt1* attenuates tumor formation in LiPten mice. Surprisingly, like LiPten mice, all LiPtenA1 animals developed macroscopic tumor nodules by 12 months of age (Fig. 4A d1, e1; B). This observation differed from the tumor-protective effects of AKT2 loss in LiPten mice^8^ and the phenotypic switch to polycystic liver disease (Fig. 4A f1; B). Consistent with the role of AKT2 in mediating PTEN-induced liver tumorigenesis, hepatocytes deficient in *Akt2* but not *Akt1* (Fig. S2A) demonstrated decreased self-renewal under anchorage-independent growth conditions (Fig. S2B) and increased dose-dependent sensitivity to sorafenib treatment (Fig. S2C), although loss of AKT1 had a greater effect on reducing cell proliferation (Fig. S2D).

**Figure 4.**
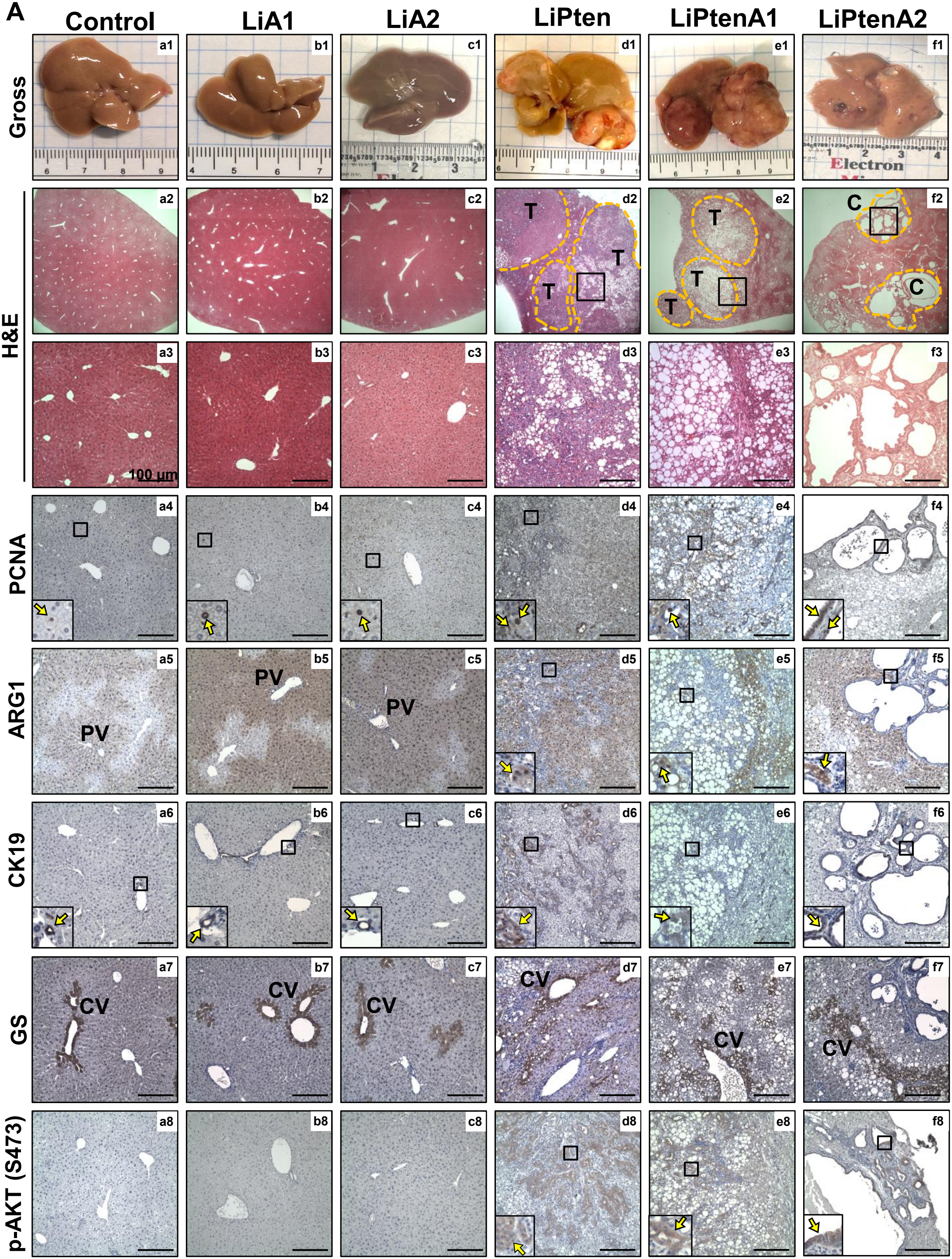
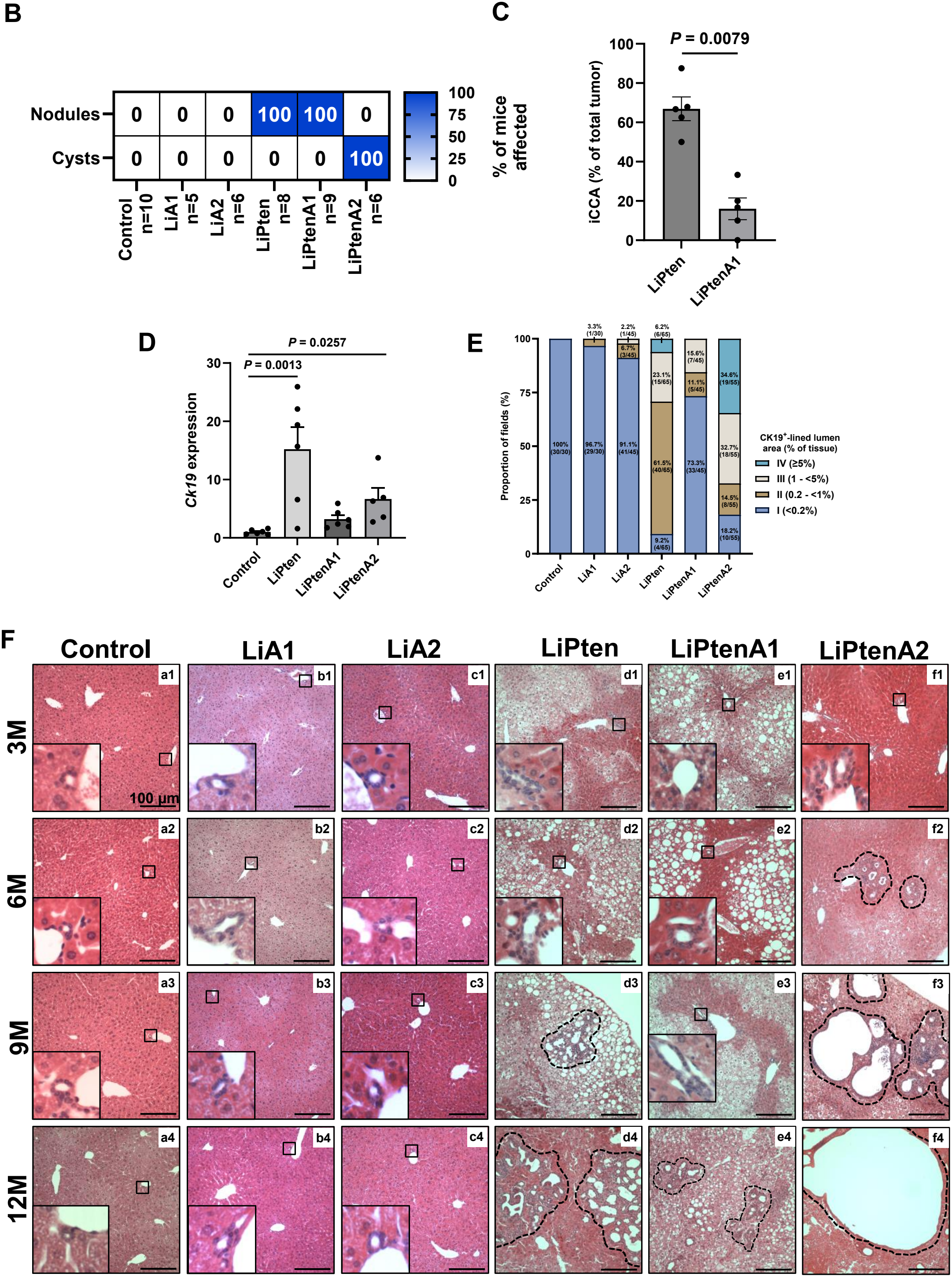
*Akt1* deletion abrogates iCCA component of mixed tumors in LiPten mice and restricts bile duct ectasia. A. Representative images of gross livers (a1-f1), H&E (a2-f2, a3-f3), and immunostaining for PCNA (a4-f4), ARG1 (a5-f5), CK19 (a6-f6), GS (a7-f7), and p-AKT (S473; a8-f8) in livers of 12-month-old male mice. Yellow arrows point at cells expressing protein of interest. PV, portal vein; CV, central vein; ruler increment, 1 mm; scale bar, 100 μm. B. Quantification of macroscopic liver nodules and cysts in 12-month-old male mice. C. Percentage of tumors in LiPten and LiPtenA1 mice that are iCCA. D. Relative qPCR *Ck19* expression in liver tissues of mice. E. Distribution of CK19^+^-lined lumen area across genotypes. Stacked bars show the percentage of microscopic fields in each of four categories, defined by the percentage of tissue area occupied by CK19^+^-lined lumen. F. Representative H&E images of bile ducts and cystic regions of 3-(a1-f1), 6-(a2-f2), 9-(a3-f3), and 12-month-old (a4-f4) mice of indicated genotypes. Scale bar, 100 μm.

Given the strikingly different liver phenotypes resulting from AKT1 vs. AKT2 loss in LiPten livers, we performed microscopic analyses to evaluate changes in liver architecture and cellular composition of these livers. LiPten livers showed features of micro- and macrovesicular steatosis and focal lesions with fibrosis and marked cell dysplasia (Fig. 4A d2-3), along with prominent ductular proliferation and ectasia and focal lobular lymphocyte infiltration (data not shown). LiPten tumors resembled combined HCC-iCCA, showing features of both hepatocyte and cholangiocyte proliferation based on expression of PCNA and ARG1 and CK19, respectively (Fig. 4A d4-6). In addition, proliferating PCNA-positive tumors exhibited high levels of activated AKT (p-AKT S473) (Fig. 4A d8).

In contrast, the majority of LiPtenA1 tumors resembled fatty nodule-like HCCs (Fig. 4A e2-3; C). Fatty nodules were comprised of predominantly ARG1-positive hepatocytes, with clusters of CK19- and p-AKT-positive cholangiocytes infiltrating these tumors (Fig. 4A e4-8). Tumor adjacent hepatocytes of LiPtenA1 mice also expressed p-AKT (Fig. 4A e8). Like LiPten livers, LiPtenA1 livers also showed features of micro- and macrovesicular steatosis but had lower expression of *Ck19* and restricted age-dependent bile duct ectasia (4D-F). Conversely, livers of LiPtenA2 mice exhibited focal ductular proliferation with chronic inflammation (data not shown), duct ectasia, and formation of cysts of various sizes (Fig. 4A). These cysts were lined by single or multiple rows of PCNA- and CK19-positive cholangiocytes, which also expressed high levels of p-AKT (Fig. 4A f2-8). These cystic regions were surrounded by ARG1-positive periportal hepatocytes (Fig. 4A f5). The rest of the non-cystic liver exhibited zone 2 and zone 3 micro- and macrovesicular steatosis (data not shown).

Together, our findings suggest that loss of AKT2 in LiPten mice abrogates tumor formation but permits proliferation of p-AKT-positive cholangiocytes lining cysts. In contrast, loss of AKT1 in LiPten mice shifts c-HCC-iCCA phenotype to predominantly fatty nodule-like HCCs, and restricted dilation of bile ducts. Off note, loss of neither AKT1 nor AKT2 in PTEN-intact livers resulted in changes of liver morphology or alter cellular architecture in 12-month-old animals (Fig. 4A b1-7, c1-7). Furthermore, p-AKT (S473) was not detected in livers of overnight fasted control, LiA1, or LiA2 mice (Fig. 4B b8, c8). Thus, unique phenotypes observed in LiPtenA1 or LiPtenA2 livers are dependent on PTEN loss.

### 1.4. *Akt1* deletion in LiPten mice impairs hepatomegaly and bile duct ectasia in a cholestatic liver injury model

Given the robust development of liver cysts in the LiPtenA2 mice, while loss of *Akt1* restricted dilation of bile ducts (Fig. 4A), we sought to investigate the role of AKT1 loss on bile duct proliferation. We maintained 3-month-old control, LiPten, LiPtenA1, and LiPtenA2 animals on 3,5-diethoxycarbonyl-1,4-dihydrocollidine (DDC; 0.05% w/w) diet for 3 months (Fig. 5A). DDC diet is commonly used to induce cholestasis, liver injury, and proliferation of progenitor and cholangiocyte cells^46^. DDC feeding resulted in a significant increase in normalized liver weight in control, LiPten, and LiPtenA2 groups by 1.8-, 2.2, and 3.1-fold, respectively, when compared to age-matched mice of respective genotypes that were fed normal chow diet (Fig. 5B). Notably, LiPtenA1 DDC-fed mice had an insignificant 1.4-fold increase in normalized liver weight vs. normal chow LiPtenA1 animals (Fig. 5B). At the tissue level, DDC diet induced ductular reactions around portal vein areas in control mice, with accumulation of protoporphyrin pigment in bile ducts and periportal inflammation (Fig. 5C a2-3). Ductular reaction cells were positive for CK19, and some cells were proliferating as confirmed by PCNA expression (Fig. 5C a4-5). Ductular cells were surrounded by ARG1-positive hepatocyte-like cells, suggesting that ductular reactions were occurring at the portal region (Fig. 5C a6). Similar to control mice, ductular reactions were observed in LiPten, LiPtenA1, and LiPtenA2 animals (Fig. 5C b1-3, c1-3, d1-3). LiPten and LiPtenA2 mice developed bile duct ectasia and cysts not observed in LiPtenA1 mice, with LiPtenA2 mice having largest bile duct cysts that resemble iCCA (Fig. 5C d2-3). Together, these data suggest a unique role for AKT1 but not AKT2 in expansion of cholangiocyte compartment during liver injury in both steatotic and cholestatic liver injury models.

**Figure 5.**
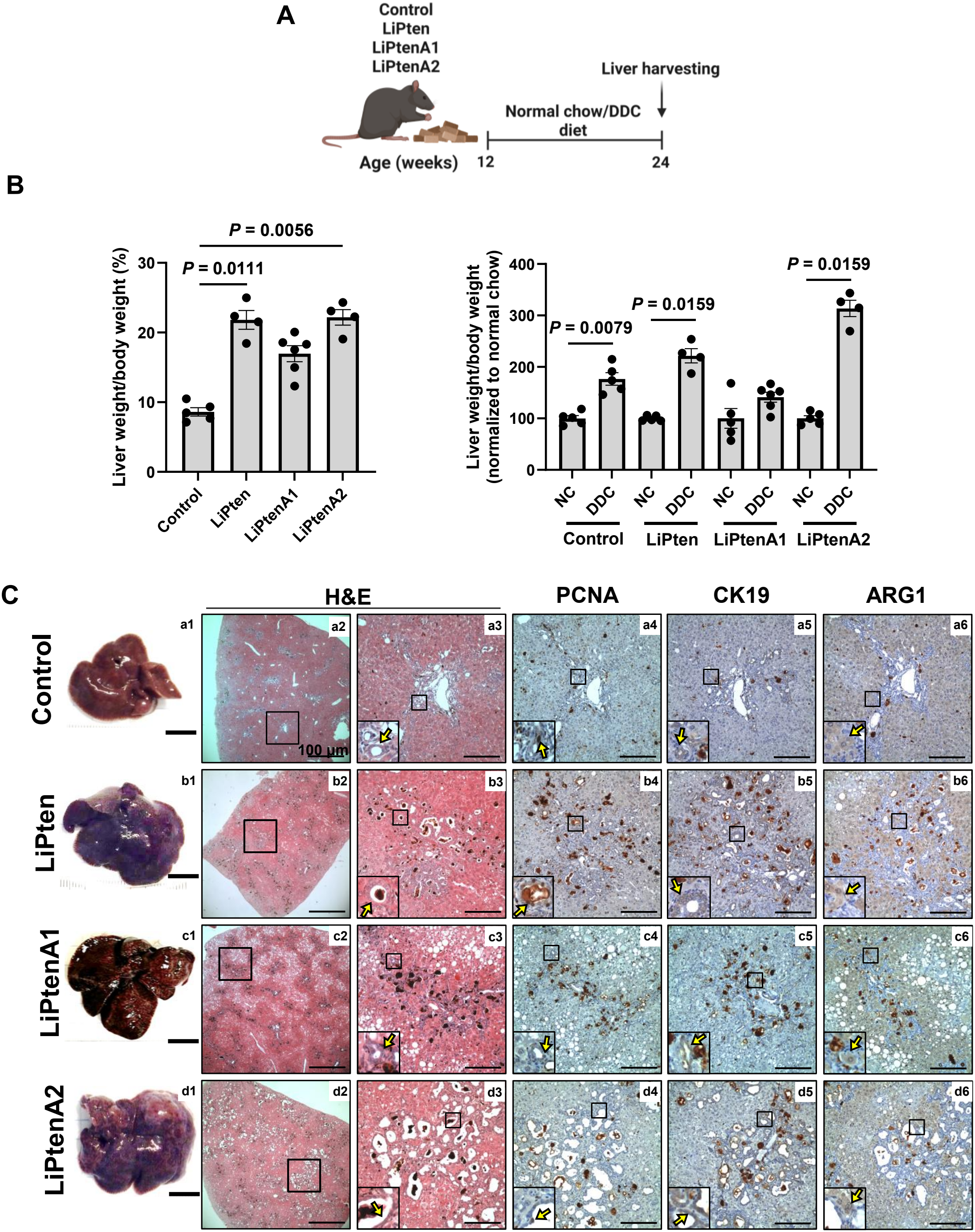
AKT1 loss in LiPten mice arrests bile duct ectasia and hepatomegaly development in a cholestatic liver injury model. A. Schematic of the feeding protocol. 12-week-old mice of indicated genotypes were maintained on normal chow or normal chow supplemented with 3,5-diethoxycarbonyl-1,4-dihydrocollidine (DDC; 0.05% w/w) *ad libitum* for 12 weeks, and livers were harvested. Created in BioRender. Slarve, I. (2026) https://BioRender.com/ahamh8v. B. Liver weight normalized by body weight of mice of genotypes maintained on DDC diet (left) and compared to age-matched male mice maintained on normal chow (right). C. Representative images of gross livers (a1-d1), H&E (a2-d2, a3-d3), and immunostaining for PCNA (a4-d4), ARG1 (a5-d5), and CK19 (a6-d6) in livers of mice maintained on DDC diet. Yellow arrows point at relevant cells or cells expressing protein of interest. Scale bar (a1-d1), 1 cm; scale bar (a-d, 2-6), 100 μm.

### 1.5. PTEN loss rewires liver proteome in a predominantly AKT2-dependent manner

To investigate how loss of either AKT1 or AKT2 re-shapes liver proteome in tissues with deleted or intact *Pten*, we performed data-independent acquisition by neural networks (DIA-NN) label-free quantitative proteomics on 6- and 12-month-old mouse livers of control, LiA1, LiA2, LiPten, LiPtenA1, and LiPtenA2 animals. Principal component analysis (PCA) showed the clearest separation among 6- and 12-month LiPten tissues which were most distinct from controls (Fig. 6A). LiPtenA1 and LiPtenA2 tissues were also separated from both LiPten and control livers, with some partial overlap for these two genotypes (Fig. 6A). When PI3K/AKT signaling is hyperactivated in LiPten livers, large proteomic alterations are observed, with 1,132 differentially expressed proteins (DEPs) at 6 months and 2,331 DEPs at 12 months, compared to control livers (Fig. 6B, C left, D left). Functional enrichment analysis of DEPs between steatotic precancerous LiPten livers (6-month-old) and control tissues using KEGG and WikiPathway databases identified distinct sets of altered pathways (Fig. 6C right). Among upregulated proteins, most significantly enriched KEGG terms included carbohydrate metabolism, including amino sugar and nucleotide sugar metabolism, glycolysis/gluconeogenesis, pyruvate metabolism, carbon metabolism, and starch and sucrose metabolism (Fig. 6C right). Other terms for upregulated proteins encompassed immune-related pathways, such as Fc gamma R-mediated phagocytosis and leukocyte transendothelial migration, focal adhesion, and DNA replication (Fig. 6C right). In contrast, downregulated proteins were enriched for amino acid metabolism (*e.g.*, tryptophan, phenylalanine, arginine, glycine, serine, and threonine), retinol metabolism, steroid hormone biosynthesis, and bile secretion (Fig. 6C right). Together, these findings suggest that the steatotic liver emergent from the PTEN loss shifted toward carbohydrate metabolism and proliferative and immune processes, downregulating many functions of mature, differentiated hepatocytes.

**Figure 6.**
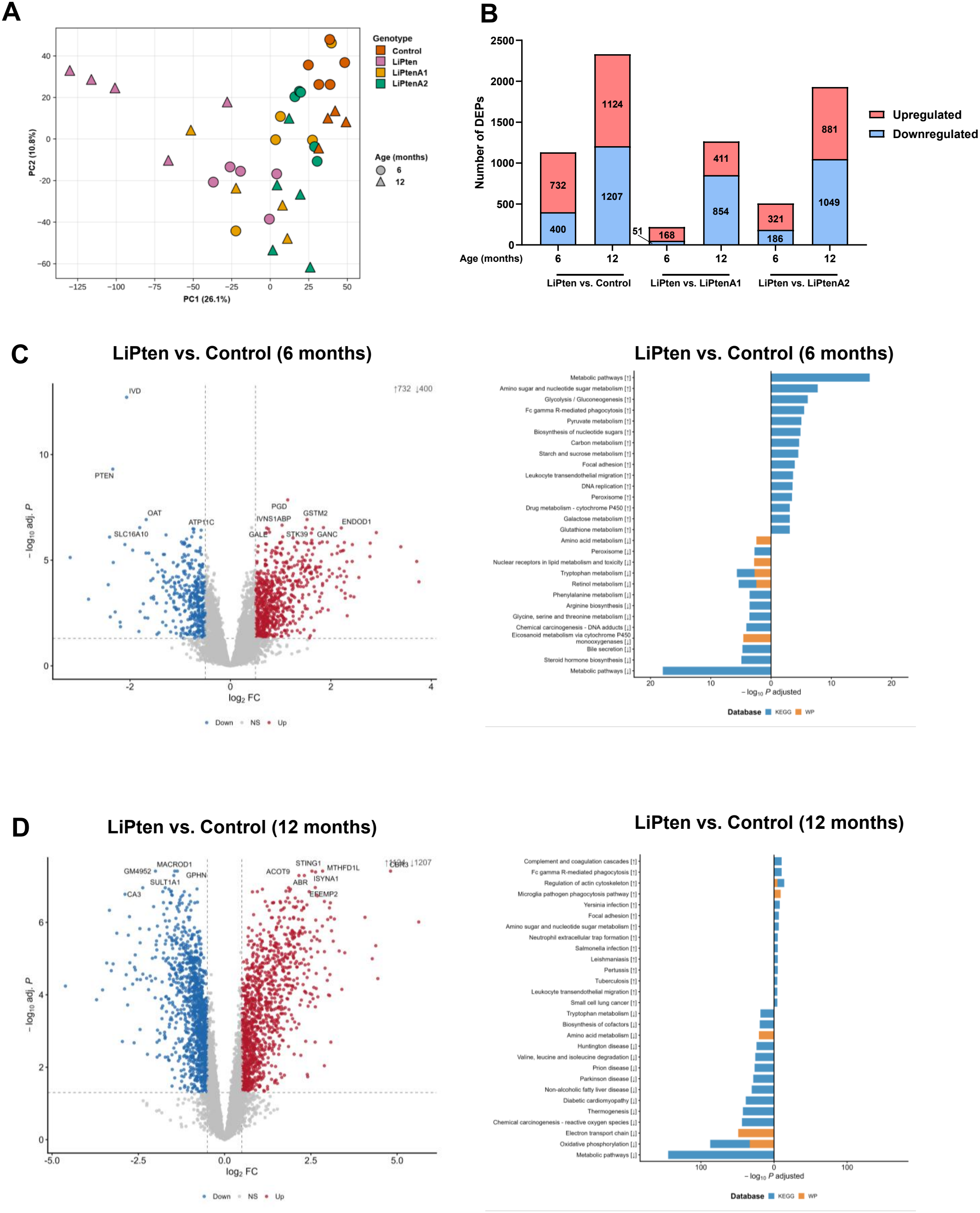
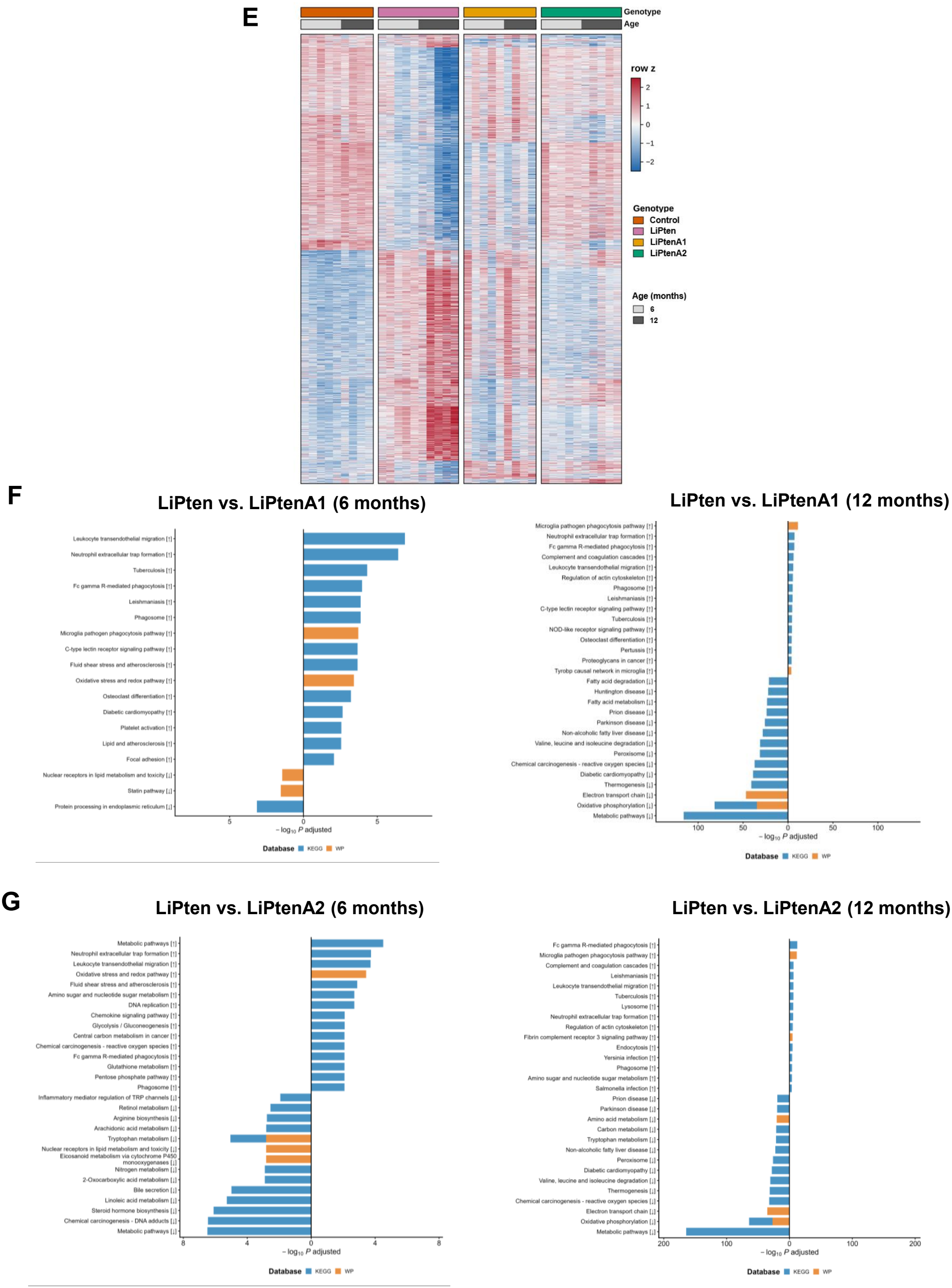
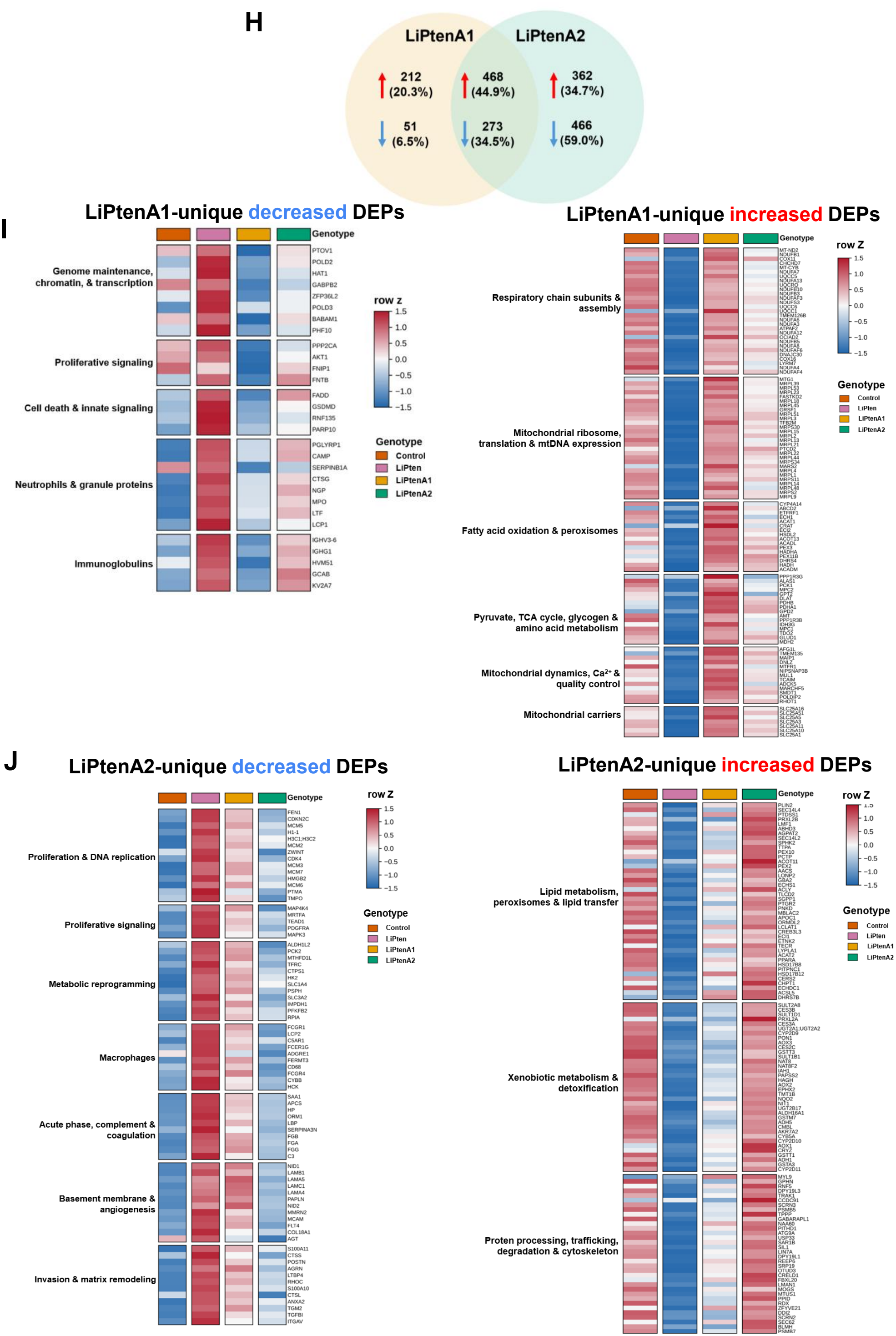
AKT2 is the predominant driver of PTEN loss-induced rewiring of hepatic proteome. A. Principal component analysis (PCA) of liver proteomes from 6- and 12-month-old control, LiPten, LiPtenA1, and LiPtenA2 mice. B. Number of differentially expressed proteins (DEPs; |log2FC| ≥ 0.5, FDR < 0.05) in LiPten mice compare with control, LiPtenA1, and LiPtenA2 mice. C, D. DEPs in LiPten vs control livers at 6 (C) and 12 (D) months of age presented as volcano plots (left) or functional enrichment analysis (right). E. Heatmap of proteins (FDR < 0.05) of control, LiPten, LiPtenA1, and LiPtenA2 livers. F, G. Functional enrichment analysis of DEPs in LiPten mice compared with LiPtenA1 (F) or LiPtenA2 (G) mice at 6 (left) and 12 (right) months of age. All enrichment analyses (C, D, F, and G) used the KEGG and WikiPathways databases. H. Proteins that were uniquely altered by AKT1 or AKT2 deficiency (1.5-fold change in LiPtenA1 vs. LiPten or LiPtenA2 vs. LiPten, adj. p ≤ 0.05). I. Heatmap representing select LiPtenA1-unique decreased (left) or increased (right) DEPs relative to LiPten mice at 12 months old. J. Heatmap representing select LiPtenA2-unique decreased (left) or increased (right) DEPs relative to LiPten mice at 12 months old.

A ∼2-fold increase in LiPten DEPs vs. controls from 6 months to 12 months reflected liver disease progression: at 12-month neoplastic timepoint, enrichment of LiPten upregulated proteins included complement and coagulation cascades, regulation of actin cytoskeleton, focal adhesion, immune processes (*e.g.*, Fc gamma R-mediated phagocytosis, neutrophil extracellular trap formation, and leukocyte transendothelial migration), and small cell lung cancer (Fig. 6D right]. Similar to 6-month-old LiPten livers, 12-month-old livers were lower in amino acid metabolism, with the addition of fatty liver disease, electron transport chain, and oxidative phosphorylation (Fig. 6D right). These findings suggest that the metabolic signature observed in 6-month LiPten tissues switched to proliferation, consistent with 12-month-old LiPten tissues containing tumors with less steatosis than 6-month-old livers (Fig. 4A d1-2). As such, our proteomics data captured disease progression from steatosis to tumors in the LiPten model.

Next, we investigated how each AKT isoform shapes the liver response to PTEN loss. Deletion of AKT isoforms demonstrated specific effects on the LiPten proteome, with loss of AKT2 leading to 507 DEPs at 6 months and increasing to 1,930 DEPs at 12 months, and loss of AKT1 yielding 219 DEPs at 6 and 1,265 DEPs at 12 months, respectively (Fig. 6B, E). At the steatotic stage (6 months), functional enrichment analysis revealed that loss of either AKT1 or AKT2 in LiPten mice resulted in downregulation of immune processes (*e.g*., leukocyte transendothelial migration, neutrophil extracellular trap formation, Fc gamma R mediated phagocytosis), as well as oxidative stress and redox pathway, while inducing nuclear receptors in lipid metabolism and toxicity (Fig. 6F left, G left). Conversely, loss of AKT1 in LiPten mice induced statin pathway and protein processing in endoplasmic reticulum while decreasing focal adhesion and microglia pathogen phagocytosis pathway, among others (Fig. 6F left). AKT2 loss, on the other hand, had a broader effect on metabolic reprogramming of LiPten livers, reducing expression of proteins enriched for glycolysis/gluconeogenesis, pentose phosphate pathway, central carbon metabolism in cancer, amino sugar and nucleotide sugar metabolism, DNA replication, and chemokine signaling pathway, while inducing cytochrome p450, steroid, bile, and amino acid metabolism (Fig. 6G left). Thus, while loss of both AKTs induced shared responses in LiPten livers, compared to AKT1, AKT2 appeared to be the dominant effector driving liver metabolic conditions at least under the PTEN-deficient conditions.

At the neoplastic 12-month-old timepoint, similar to the steatotic stage, loss of either AKT in LiPten mice decreased expression of proteins enriched in immune related processes, complement and coagulation cascades, and regulation of actin cytoskeleton, while shared induced proteins were enriched in oxidative phosphorylation, electron transport chain, and fatty liver disease, among others (Fig. 6F right, G right). To further investigate the unique effects of AKT isoform-specific roles on the LiPten proteome, we identified proteins that were uniquely altered by AKT1 or AKT2 deficiency (1.5-fold change in LiPtenA1 vs. LiPten or LiPtenA2 vs. LiPten, adj. p ≤ 0.05). A total of 790 proteins were significantly downregulated due to loss of AKTs. Among them, 34.5% (273/790) were shared by LiPtenA1 and LiPtenA2 animals while 6.5% (51/790) and 59.0% (466/790) were uniquely downregulated due to AKT1 and AKT2 loss, respectively (Fig. 6H). Among the 1,042 significantly upregulated proteins due to loss of AKTs, 44.9% (468/1,042) responded to loss of either AKT, while 20.5% (212/1,052) and 34.7% (362/1,052) increasing due to deletion of *Akt1* or *Akt2* only, respectively (Fig. 6H). Together, proteomic profiling supports AKT2 as the predominant isoform loss of which more strongly affects protein expression in LiPten livers.

We analyzed these proteomics data from the 12-month-old livers further and showed that the 51 uniquely downregulated proteins in LiPtenA1 livers included immunoglobulins and neutrophil-associated factors such as MPO, LTF, and CAMP, suggesting that AKT1 loss predominantly remodels neutrophil population (Fig. 6I left). Conversely, 212 proteins uniquely increased in LiPtenA1 livers relative to LiPten livers were overwhelmingly mitochondrial, including those involved in Complex I (*e.g.*, NDUF family members), mitochondrial translation (mostly MRPL and MRPS ribosomal subunits), and mitochondrial carriers (SLC25 family) (Fig. 6I right). Hence, when AKT1 is absent, LiPten livers undergo induced mitochondrial biogenesis and develop enhanced oxidative phosphorylation capacity.

In contrast, AKT2 loss in LiPtenA2 mice suppressed many tumor-supporting programs, while restoring functional hepatocyte processes. The 466 uniquely downregulated proteins spanned proliferation (*e.g.*, CDK4, MCM proteins), basement membrane and extracellular matrix components (*e.g.*, laminins, nidogens), and acute-phase proteins (*e.g.*, SAA1, APCS, ORM1), consistent with absence of tumors of these livers (Fig. 6J left). Loss of AKT2 also uniquely reduced expression of proteins associated with macrophages (*e.g.*, CD68) (Fig. 6J left). On the other hand, 362 uniquely induced proteins reflected a well-differentiated and functional hepatocyte proteome, including amino acid catabolic pathways (*e.g.*, tryptophan, tyrosine, phenylalanine, histidine, serine, glycine, and methionine catabolism) and detoxification (*e.g.*, CYPs, sulfotransferases, carboxylesterases, and oxidoreductases) [Fig. 6J right and data not shown]. Expression of zonation markers were also restored in LiPtenA2 livers, including GS for perivenous hepatocytes and ARG1 for periportal enzymes. Thus, unlike LiPten and LiPtenA1 livers, LiPtenA2 livers preserved their well differentiated functional hepatocyte state with cells supporting amino acid catabolic and detoxification processes.

### 1.6. In *Pten*-intact livers, AKT2 shapes hepatic proteome, while AKT1 is dispensable

We also analyzed the AKT isoform shared and unique proteomes in *Pten*-intact livers with restricted PI3K/AKT signaling. PCA plot revealed that at both 6- and 12-month timepoints, LiA2 but not LiA1 livers were clustering away from controls (Fig. S3A). Strikingly, deletion of *Akt1* in the *Pten*-intact liver did not produce any detectable proteomic changes other than validating AKT1 loss in 6- and 12-month livers (Fig. S3B, C). In contrast, deletion of *Akt2* resulted in 190 DEPs at 6 months and 88 at 12 months (Fig. S3B, D left, E left). At both 6 and 12 month timepoints, enrichment analysis of LiA2-driven changes revealed perturbations in cholesterol biosynthesis, steroid biosynthesis, and fatty acid biosynthesis, consistent with the role of AKT2 being the predominant AKT isoform expressed in the liver and its role in hepatic lipid metabolism (Fig. S3D right, E right)^9,47^. Thus, these proteomics data indicate a minor role for AKT1 in hepatic biology, the loss of AKT1 activity compensated by other molecules, perhaps AKT2 or AKT3 in LiA1 livers. Furthermore, AKT2 was the leading isoform in the liver under normal physiological conditions where PI3K/AKT signaling is restrained with intact *Pten*, reflecting a larger effect of AKT2 isoform loss in LiPten livers.

### 1.7. *Pten* loss in the liver increases basophilic AGC kinase signaling in a partially AKT-dependent manner

To determine how PTEN loss reshapes liver kinase signaling, and the extent to which this process depends on AKT1 and AKT2, we complemented global proteomic profiling with phosphoproteomic analyses. A total of 6,648 phosphosites were identified, of which phosphorylated serine accounted for 89.0% (Fig. 7A). PCA revealed that at both ages, LiPten livers showed greater separation from controls, with 2,119 and 1,514 differentially expressed phosphorylation sites at 6 and 12 months, respectively (Fig. 7B, C). Partial overlap between LiPtenA1 and LiPtenA2 livers was observed, although LiPtenA2 livers displayed a greater degree of separation from LiPten livers with more altered phosphosites than LiPtenA1 mice (Fig. 7B, C). Thus, these data suggest that PTEN loss alone strongly rewires liver phosphoproteome, with AKT2 loss having a greater effect on LiPten phosphoproteome than AKT1 loss, mirroring our proteomic findings.

**Figure 7.**
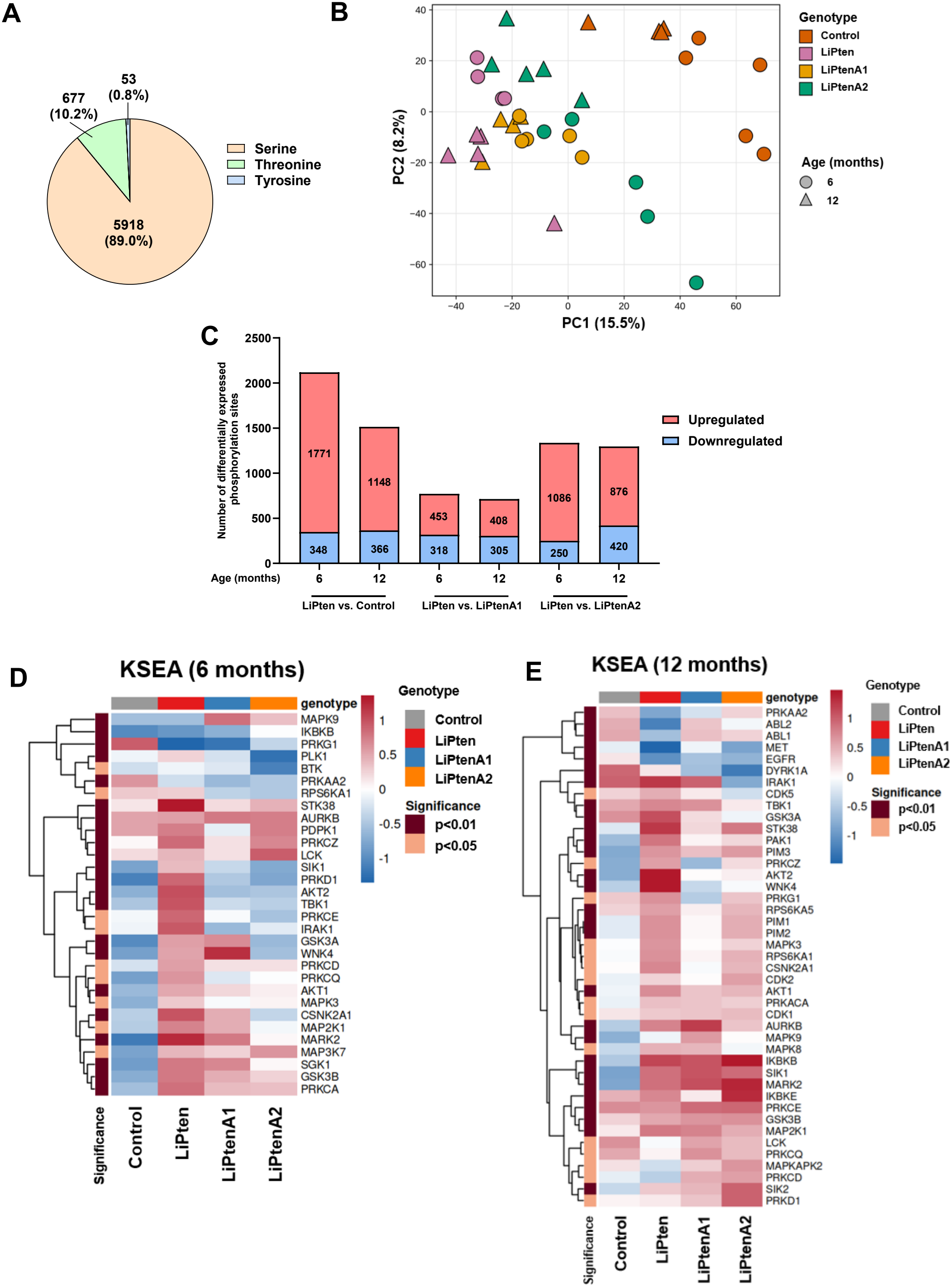
AKT1 and AKT2 loss in LiPten mice produce shared and unique kinase profiles. A. Distribution of identified serine, threonine, and tyrosine phosphorylated sites. B. Principal component analysis (PCA) of liver phosphoproteomes from 6- and 12-month-old control, LiPten, LiPtenA1, and LiPtenA2 mice. C. Number of differentially expressed phosphoroteins (DEPs; |log2FC| ≥ 0.5, FDR < 0.05) in LiPten mice compared with control, LiPtenA1, and LiPtenA2 mice. D. Heatmap of inferred kinase activities from KSEA of phosphosite changes in control, LiPten, LiPtenA1, and LiPtenA2 6-month-old livers. E. Heatmap of inferred kinase activities from KSEA of phosphosite changes in control, LiPten, LiPtenA1, and LiPtenA2 12-month-old livers.

To better understand how the kinase signaling is affected due to loss of PTEN alone or combined with AKTs, we performed kinase-substrate enrichment analysis (KSEA) using phosphosite-level data, where kinase activity was inferred from known kinase-substrate relationships from PhosphoSitePlus and motif-based substrate matching using 15-mer flanking sequences. At 6-month steatotic preneoplastic timepoint, LiPten livers displayed activation of a broad basophilic block of kinases (*e.g.*, AKT1, AKT2, and SGK1), the ERK axis (MAP2K1, MAPK3), casein kinase 2 (CSNK2A1), GSK3A and GSK3B, and stress and immune kinases (TBK1, MAP3K7, IRAK1) (Fig. 7D, S4A left). This increase in basophilic kinase activity persisted in 12-month-old tumor-bearing livers, particularly for AKT2, while the signal from casein kinase 2, GSK3A/B, and the immune kinases TBK1, MAP3K7, and IRAK1 was no longer present (Fig. 7E, S4A right). Conversely, a signature of mitotic kinase activation emerged, comprised of PLK1, PAK1, and PIM1-3, with reduced tyrosine kinase inferred activity (ABL1, ABL2, EGFR, and MET) (Fig. 7E, S4A right). The relative contribution of the AKT changed over time: at 6 months, AKT1 and AKT2 demonstrated relatively similar degree of activation (logFC 1.12 vs. 1.73), whereas at 12 months, AKT2 activity exceeded AKT1 by approximately 3-fold (logFC 2.25 vs. 0.82) [Fig. S4A]. Together, these data indicate that basophilic AGC kinase activity is increased in LiPten liver across the disease spectrum, particularly AKT2.

Next, we compared phosphoproteomes of LiPten vs. LiPtenA1 and LiPten vs. LiPtenA2 mice to identify kinases dependent on each AKT isoform. At 6 months, when both LiPten and LiPtenA1 livers are steatotic and LiPtenA2 livers show reduced fat accumulation, shared kinases responding to deletion of either isoform included STK38, PRKD1, and TBK1 (Fig. 7D, S4B left, C left). Reduced activity of this module following loss of either AKT isoform therefore suggesting shared function in sustaining lipid and inflammatory signaling following PTEN loss.

In contrast, LiPtenA1 mice showed increased MAPK9 (JNK2) activity (Fig. 7D, S4B left). Combined deficiency of JNK1 and JNK2 abrogates steatosis and induces iCCA development^50^. Elevated inferred activity of JNK2 in LiPtenA1 livers therefore is consistent with the presence of steatosis in these livers and the absence of iCCA component relative to LiPten animals.

Loss of AKT2 in LiPten mice had a broader effect on LiPten kinome, reducing inferred activities of PRKCE, MARK2, PLK1, GSK3A, SIK1, and CSNK2A1, among others (Fig. 7D, S4C left). Several of these kinases converge on hepatic lipid handling: PRKCE, activated by DAG, mediates lipid-induced hepatic insulin resistance^48^; SIK1 has been shown to regulate SREBP-1c-dependent liver lipogenesis^49^; and GSK3A is a negative regulator of glycogen synthesis, with its loss improving glucose and insulin sensitivity in mice^50^. Other kinases relate to cellular organization and proliferation: MARK2 establishes cell polarity and modulates microtubule stability^51^; CSNK2A1 shows broad involvement in cancer such as inhibition of apoptosis and modulation of cell cycle^52^; and PLK1 plays a critical role in cell division^53^. AKT2 therefore sustains both the metabolic and the proliferative arms of the kinases induced due to PTEN loss.

By 12 months, when LiPten and LiPtenA1 mice developed tumors and LiPtenA2 mice display PCLD, the isoform-dependent kinase had narrowed considerably (Fig. 7E). In contrast to the preneoplastic timepoint, several kinases exhibited elevated inferred activity in the double knockouts relative to LiPten mice. Notably, non-receptor tyrosine kinases ABL1 and ABL2 were elevated in LiPtenA1 animals (Fig. 7E, S4B right). ABL1 is overexpressed in HCC patients and correlates with shorter survival, and its hepatic ablation decreases HCC tumor formation and prolongs survival in mice^54^; these findings are consistent with the presence of HCC nodules in LiPtenA1 livers. In contrast, LiPtenA2 mice had elevated inferred activity of PRKAA2 and MAPKAPK2 (Fig. 7E). PRKAA2 is the principal sensor of energy in the liver^55^, consistent with greater proportion of differentiated and functional hepatocytes in LiPtenA2 livers relative to LiPten livers. MAPKAPK2 acts downstream of p38 to induce expression of proinflammatory cytokines, and pharmacological inhibition of MAPKAPK2 in a mouse model of primary sclerosing cholangitis reduced bile duct fibrosis and inflammation^56^. Thus, induction of MAPKAPK2 in LiPtenA2 livers could reflect the presence of cystic lesions and surrounding fibrotic stroma.

At the 12-month timepoint, therefore, loss of either AKT isoform produced kinase activity profiles corresponding to the distinct hepatic phenotypes of each mouse model, although isoform-specific differences were narrower than at 6 months, likely reflecting the substantial differences in cellular composition between these livers. Off note, in *Pten*-intact livers, loss of AKT2 rather than AKT1 produced a greater effect on phosphosite abundance in control livers (Fig. S5A, B). Notably, LiA2 livers showed sustained inflammatory kinase activation, with JNK1 (MAPK8) and JNK2 (MAPK9) significantly up at both 6 and 12 months. Loss of AKT2 was compensated for by broad growth and proliferation kinase activation at 6 months, including AKT1, CDK4, SGK1, among others, while PIM3 emerged at 12 months (Fig. S5 C, D, F). Loss of AKT1, similarly, appeared to be compensated for by AKT2 and CDK4 at 6 months and PIM3 at 12 months (Fig. S5 C-E). Thus, under restrained PI3K/PTEN signaling, deficiency in AKT1 or AKT2 produces both overlapping and kinase profiles, with AKT2 loss having a greater effect, though they seem to compensate for each other’s functions.

### 1.8. Analysis of kinase substrate phosphorylation motifs revealed unique signatures in LiPtenA1 and LiPtenA2 models

To identify kinase substrate recognition motif features that distinguish AKT1- from AKT2-dependent phosphorylation, each phosphorylated site was scored for retention of phosphorylation in the absence of AKT1 or AKT2. These sites were then compared to those detected in the PTEN-deficient livers where both AKT isoforms are hyperactivated. Phosphorylated sites in the top quartile for each isoform-specific knockout model were compared with sites phosphorylation of which was retained in both knockouts. Position-specific amino acid analysis with iceLogo revealed that LiPtenA1 motifs were enriched in acidic amino acids, aspartic acid at position +1 and glutamic acid at position +3 relative to phosphorylated serine (Fig. 8A, B left). In contrast, LiPtenA2 motifs contained proline at -2 and +1 positions relative to phosphorylation site, both at serine and threonine (Fig. 8A, B right). These patterns suggested activation of acidophilic and proline directed kinases in livers of LiPtenA1 and LiPtenA2 models, respectively. Gene ontology Cellular Compartment enrichment of LiPtenA1- and LiPtenA2-dependent phosphorylation sites revealed that LiPtenA2-enriched phosphorylation occurred on microtubule-associated proteins, while LiPtenA1-enriched phosphorylation – on actin cytoskeleton (Fig. 8C). Thus, phosphorylation networks resulting from isoform-specific loss suggested activation of different kinase effector families.

**Figure 8.**
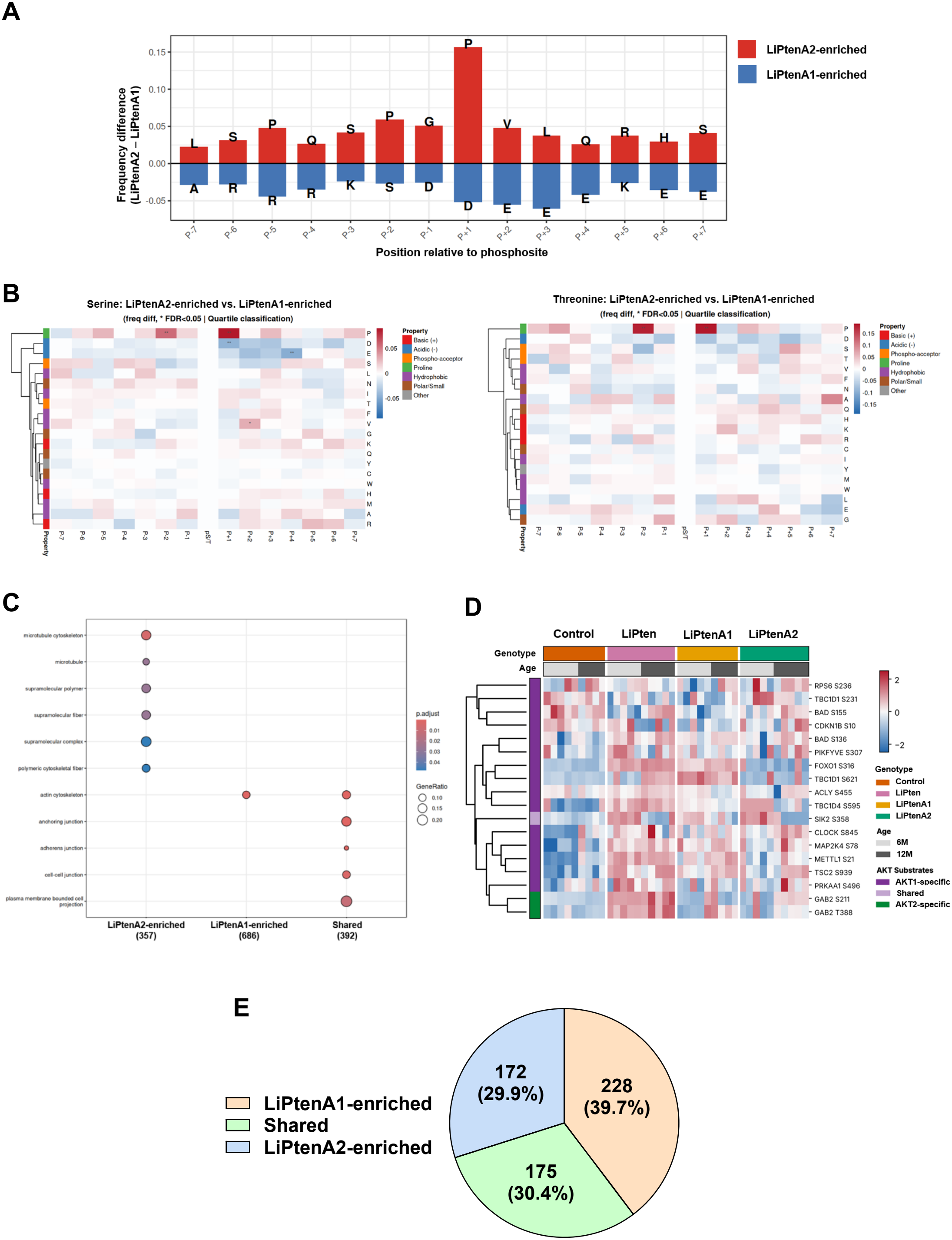
Unique phosphorylation motifs emerge following AKT1 or AKT2 loss in LiPten mice. A. Sequence logo depicting amino acid enrichment at positions P-7 to P+7 relative to the phosphoacceptor (iceLogo). Each phosphosite was scored for how much of its phosphorylation was retained in AKT1-or AKT2-deficient livers, relative to PTEN-deficient livers. Sites in the top quartile of retention in each AKT isoform-specific knockout (LiPtenA1- or LiPtenA2-enriched) were compared with sites phosphorylation of which were retained in both knockout models (shared). B. Heatmap representing amino acid enrichment at positions P-7 to P+7 relative to the phosphoacceptor for phosphorylated serine (left) and threonine (right). C. GO Cellular Compartment enrichment on LiPtenA1- and LiPtenA2-enriched phosphorylation sites. D. Heatmap representing effects of AKT1 or AKT2 loss in LiPten mice on phosphorylation intensities of sites annotated as AKT1-specific, AKT2-specific, or shared substrates in PhosphoSitePlus. E. Distribution of phosphorylated R-x-x-S/T (x = any amino acid) sites categorized as LiPtenA1- or LiPtenA2-enriched.

We next examined phosphorylation of canonical direct AKT substrates in response to loss of AKT1 or AKT2. In LiPten livers, when both AKTs are hyperactivated, we detected broad elevation of AKT substrate phosphorylation (Fig. 8D). The induction was observed at both 6 and 12 months, indicating that AKT substrate phosphorylation precedes tumor development in LiPten mice and is maintained thereafter. Notably, p-FOXO1(S316) and p-TBC1D1 (S621), both annotated as AKT1-specific substrates on PhosphoSitePlus, demonstrated significantly reduced phosphorylation levels in LiPtenA2 but not LiPtenA1 model, relative to LiPten mice (Fig. 8D). Loss of AKT2 in LiPten mice also had a greater effect on phosphosites containing the minimal AKT phosphosrylation motif R-x-x-S/T (x = any residue): of 575 such sites, 228 (39.7%) retained greater phosphorylation in LiPtenA1 mice compared with 172 (29.9%) in LiPtenA2 mice (Fig. 8E).

### 1.9. Combined liver-specific loss of *Akt1* and *Akt2* in LiPten livers induces accelerated liver tumorigenesis

Thus far our data suggest that AKT1 is the predominant driver of bile duct ectasia and cholangiocyte proliferation in LiPten mice, while AKT2 is a metabolic kinase more broadly required for lipid accumulation in the liver and combined HCC-iCCA development. Thus, we hypothesized that dual loss of AKT1 and AKT2 in LiPten livers would attenuate development of fatty liver, tumor, and bile duct ectasia. To address this, we crossed LiPtenA1 and LiPtenA2 animals to generate LiPtenA1A2 mice (*Pten^loxP/loP^*, *Akt1^loxP/loP^, Akt2^loxP/loP^, Alb-Cre^+/-^*). LiA1 and LiA2 mice were crossed to generate control mice with combined loss of *Akt1* and *Akt2* (*Akt1^loxP/loxP^*; *Akt2^loxP/loxP^*; *Alb-Cre^+/-^*; LiA1A2) in the setting of wild-type PTEN. Unexpectedly, 6-7.5-month-old LiPtenA1A2 animals developed liver tumors, while LiA1A2 livers containing intact PTEN were comparable to that of controls up to 12 months of age (Fig. 19A a1, B). No differences between blood glucose and liver to body weight ratios were observed in LiA1A2 vs. control mice and LiPtenA1A2 vs. LiPten mice (Fig. 9C, D). H&E analysis of LiPtenA1A2 livers revealed predominantly central vein micro- and macrovesicular steatosis with fatty HCC-like nodules (Fig. 9A a2, a3). LiPtenA1A2 tumors were composed of ARG1-negative and positive hepatocytes, with occasional CK19-positive cholangiocytes observed in the fatty tumors (Fig. 9E). Some p-AKT (S473) in LiPtenA1A2 livers was detected with staining in membranes of hepatocytes, as well as with immunoblotting of whole livers (Fig. 9E a4, F), raising the possibility of AKT3 compensation following loss of AKT1 and AKT2 activity. Furthermore, phosphoproteomic analysis of LiPtenA1A2 livers revealed phosphorylation of AKT substrates, such as PRAS40 and TSC2, comparable to that of LiPten mice (Fig. 9G).

**Figure 9.**
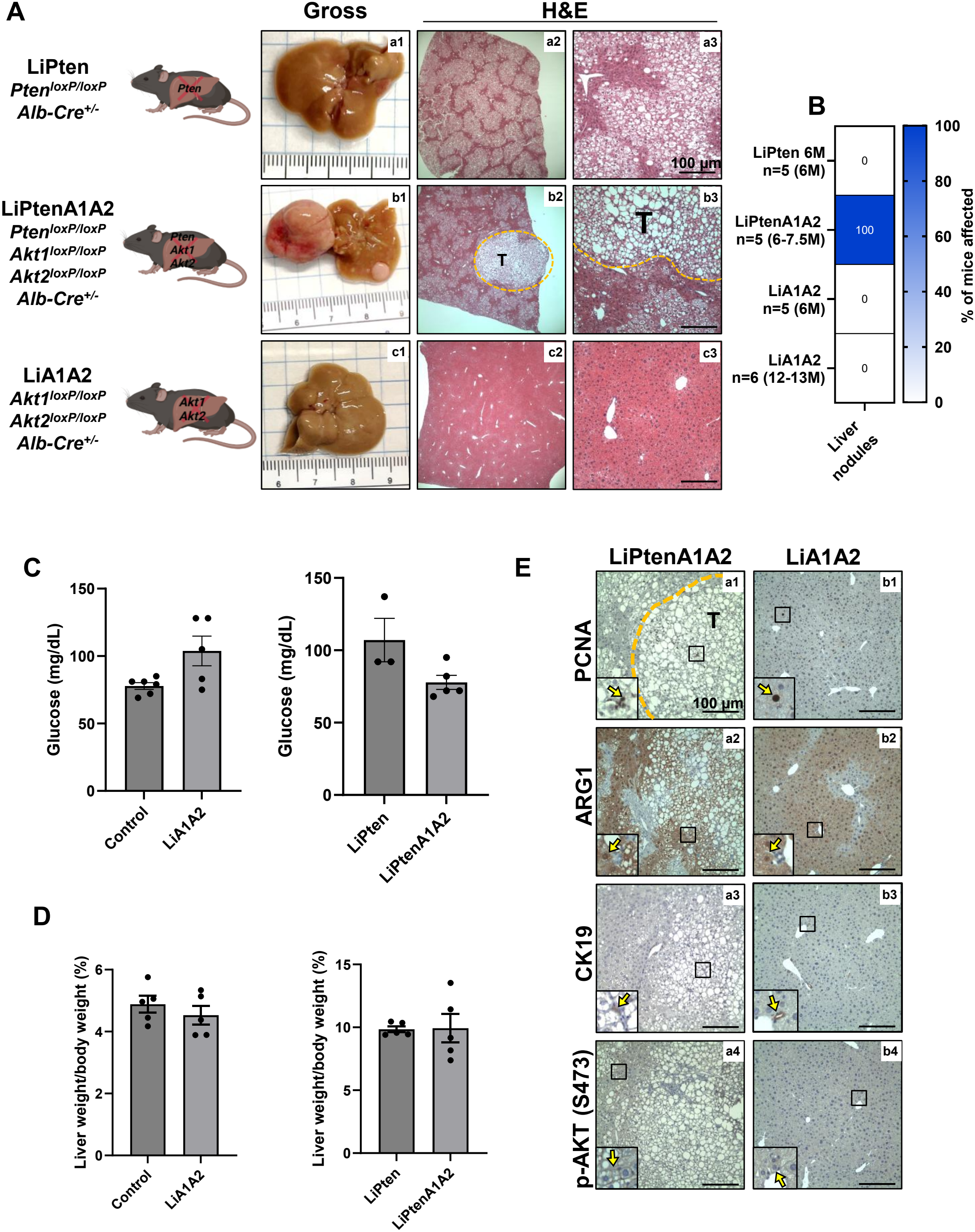
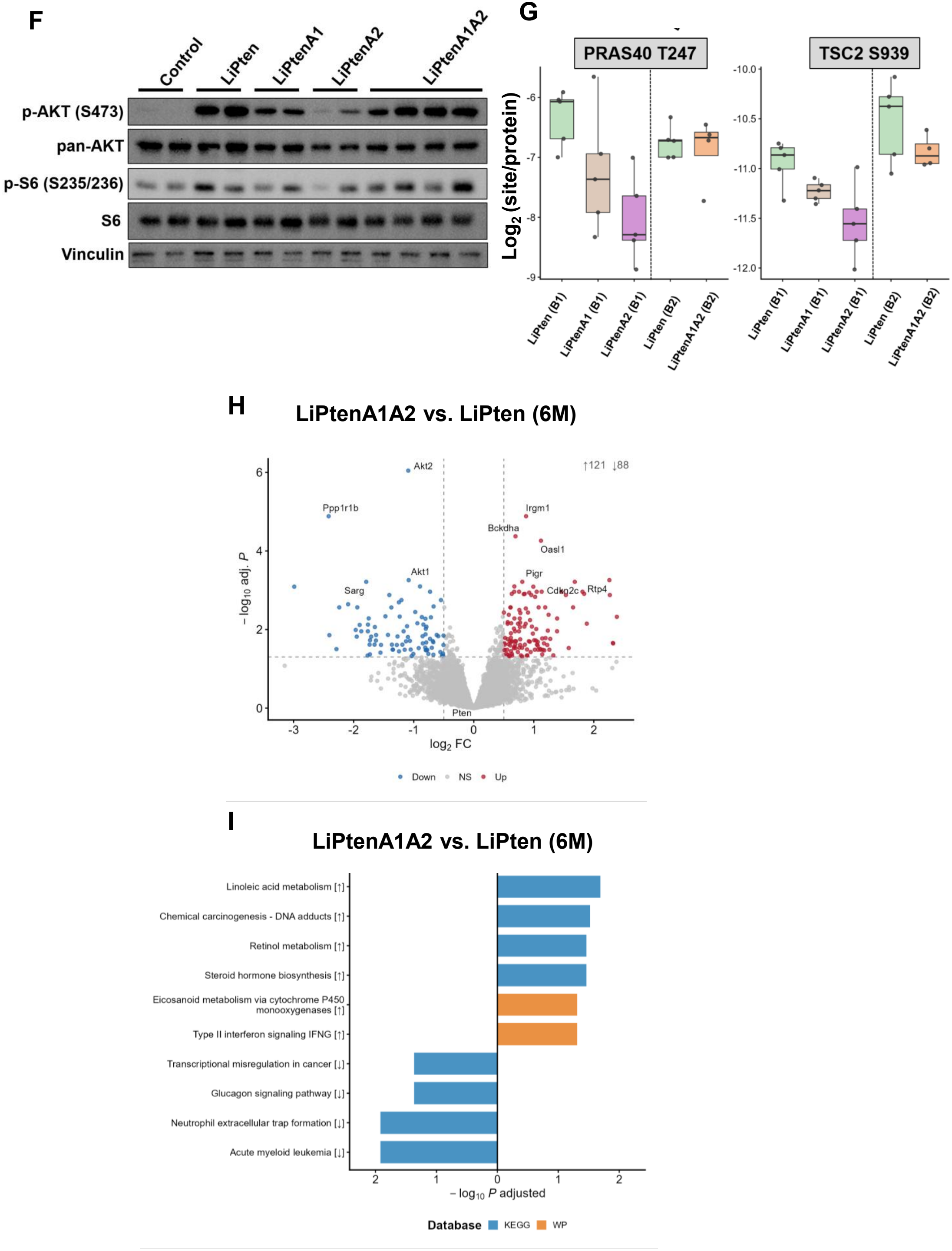
Combined loss of *Akt1* and *Akt2* in *Pten*-deficient but not *Pten*-intact livers induces accelerated tumorigenesis. A. Left, Schematic illustration of mouse models. Liver-specific deletion of *loxP*-flanked *Akt1*, *Akt2*, or *Pten* were achieved via *Alb-Cre* recombinase system. LiPten, *Pten^loxP/loxP^*; *Alb-Cre^+/-^*. LiPtenA1A2, *Pten^loxP/loP^*; *Akt1^loxP/loxP^*, *Akt2^loxP/loxP^Alb-Cre^+/-^*. LiA1A2, *Pten^loxP/loxP^*; *Akt1^loxP/loxP^*; *Akt2^loxP/loxP^*; *Alb-Cre^+/-^*. Right, Gross images (a1-c1) and H&E staining (a2-c2, a3-c3) of livers of 6-7.5-month-old male mice. T, tumor. Ruler increment, 1 mm; scale bar, 100 μm. B. Quantification of macroscopic liver nodules in 6-7.5- and 12-13-month-old male mice of respective genotypes. C. Fasting blood glucose levels in control vs. LiA1A2 (left) and LiPten vs. LiPtenA1A2 (right) 6-7.5-month-old male mice. D. Liver weight normalized by body weight of control vs. LiA1A2 (left) and LiPten vs. LiPtenA1A2 (right) 6-7.5-month-old male mice. E. immunostaining for PCNA (a1, b1), ARG1 (a2, b2), CK19 (a3, b3), and p-AKT (S473; a4, b4) in livers of 6-7.5-month-old male mice of indicated genotypes. Yellow arrows point at cells expressing protein of interest. T, tumor. Scale bar, 100 μm. F. Immunoblotting for pan-AKT, p-AKT (S473), S6, and p-S6 (S235/236) in liver tissues of 6-7.5-month-old male mice of indicated genotypes. G. Normalized phosphorylation levels of AKT substrates, PRAS40 (T247) and TSC (S939), in livers of LiPten, LiPtenA1, and LiPtenA2 (study 1) and LiPten and LiPtenA1A2 (study2) mice. H. Volcano plot depicting DEPs (|log2FC| ≥ 0.5, FDR < 0.05) in livers of 6-7.5-month-old LiPtenA1A2 vs. LiPten mice. I. Functional enrichment analysis of DEPs (|log2FC| ≥ 0.5, FDR < 0.05) in livers of 6-7.5-month-old LiPtenA1A2 vs. LiPten mice. All enrichment analyses used the KEGG and WikiPathways databases.

Relative to LiPten mice, LiPtenA1A2 livers showed induction and decrease of 121 and 88 DEPs, respectively (Fig. 9H). Functional enrichment analysis of LiPtenA1A2 livers showed induction of interferon-mediated signaling pathway (Fig. 9I). Furthermore, LiPtenA1A2 livers showed significant downregulation of cholangiocyte, progenitor, and ductular reaction associated proteins, consistent with the role of AKT1 in regulating cholangiocyte proliferation, and lower neutrophil and myeloid cell markers as seen in LiPtenA1 and LiPtenA2 livers, respectively (data not shown). Thus, combined deletion of *Akt1* and *Akt2* in LiPten mice partially recapitulated phenotypes observed due to loss of single isoforms in LiPten mice and reflected previously observed lack of clinical activity of pan-AKT inhibition in HCC and biliary cancers^30,31^.

## Discussion

This study delineated longitudinal proteomic and phosphoproteomic rewiring of the mouse liver following PTEN loss, spanning the preneoplastic fatty liver and tumor-bearing stages, and defined the contributions of individual AKT isoforms to liver disease progression. Here, we showed that (1) AKT2 is the predominant effector of the PI3K activated pathway in both *Pten*-deficient and -intact conditions; (2) in steatotic and cholestatic liver injury models, AKT1 loss protects mice against bile duct ectasia and iCCA development, while AKT2 loss is dispensable; and (3) combined liver-specific loss of AKT1 and AKT2 induces accelerated liver tumorigenesis in *Pten*-deficient but not *Pten*-intact livers. Together, these data establish isoform-specific contributions to PI3K/PTEN signaling and provide a rationale for isoform-selective rather than AKT1/AKT2 dual inhibition in *Pten*-deficient liver cancer (Fig. 10).

**Figure 10.**
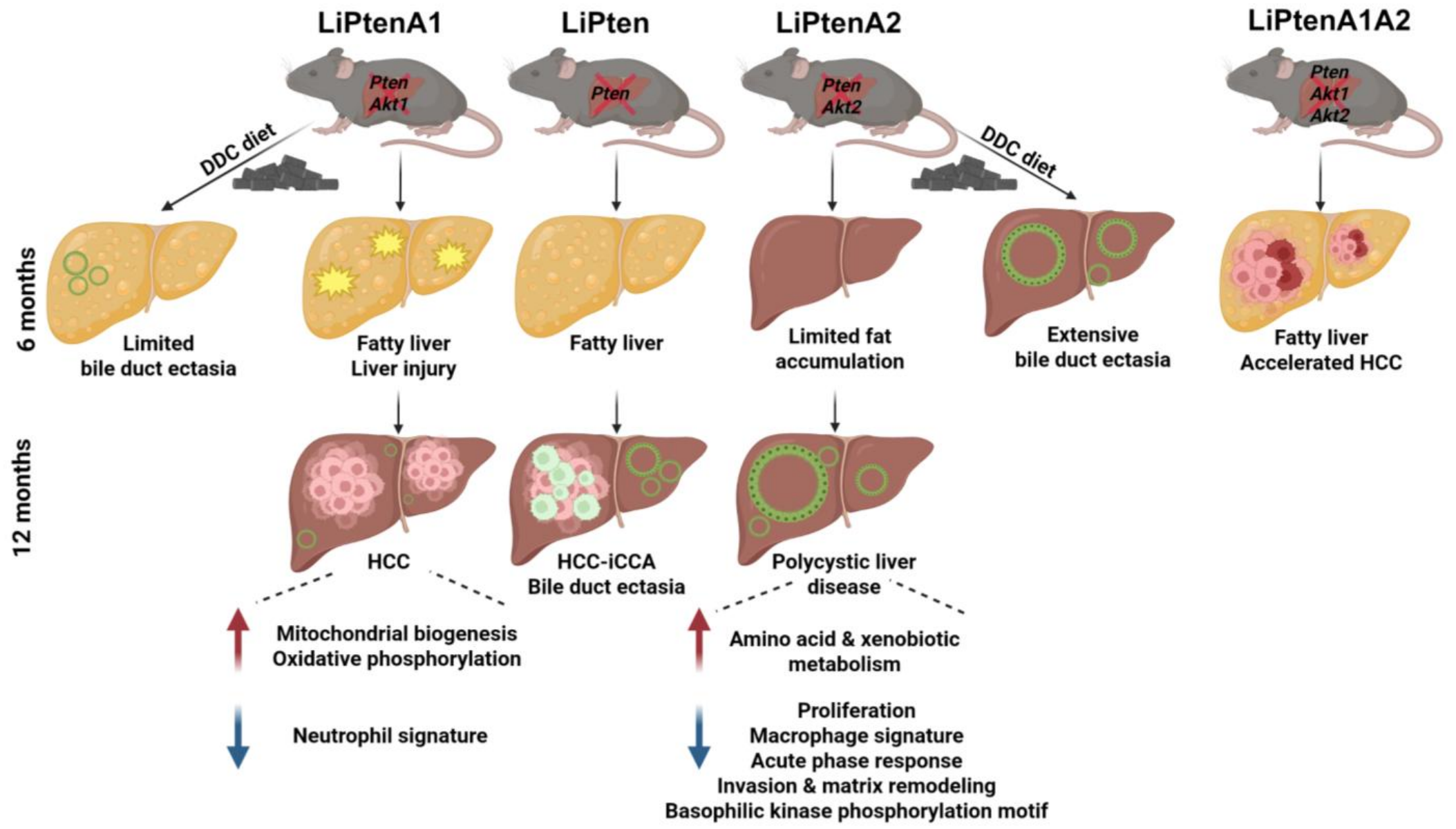
Proposed schematic of how AKT1 and AKT2 regulate PTEN loss-induced hepatic steatosis and tumorigenesis. Created in BioRender. Slarve, I. (2026) https://BioRender.com/5ks28xv

*Pten* deletion, whether targeted to albumin-expressing cells (LiPten), or specific to hepatocytes (*Pten^loxP/loxP^*; *R26R^YFP^*; AAV8-TBG-Cre; HepPten) or cholangiocytes (*Pten*^loxP/loxP^*; R26R*^YFP^; SOX9-Cre^ERT^ + tamoxifen; ChoPten), hyperactivates AKT and drives combined HCC-iCCA development^8^. We previously reported that loss of AKT2 activity in LiPten mice, whether whole-body (*Akt2^-/-^*; *Pten^loxP/loxP^*; *Alb-Cre^+/-^*; A2-LiPten) or liver-specific (LiPtenA2), abrogated tumor development^7,8^. Here, we provide the molecular basis for this observation: AKT2 was found to be the predominantly active kinase in LiPten livers at both the steatotic preneoplastic and tumor-bearing stages, and AKT2 loss perturbed the *Pten*-deficient hepatic proteome and phosphoproteome far more extensively than *Akt1* deletion, spanning lipid, inflammatory, and cell-cycle programs.

Previously, we postulated that tumor ablation due to loss of AKT2 in LiPten mice is dependent liver injury driven by hepatic steatosis, as A2-LiPten mice with cholestatic livery injury induced by DDC diet development expansive progenitor cell and cholangiocyte proliferation and premalignant lesions^7^. AKT2 loss was likewise dispensable for expansion of the biliary compartment in LiPtenA2 model as these mice further induced bile duct ectasia in LiPten mice, which progressed to cysts in older animals^8^. Conversely, hepatic hyperactivation of AKT2 via the *E17K* mutation produced HCC but not iCCA^57^. Together with current findings of AKT2 as the metabolic kinase mediating PI3K signaling following PTEN loss, these data suggest a role for AKT2 in inducing liver injury as the prerequisite for tumorigenesis^10^ while assigning a minor role in cholangiocyte proliferation.

In contrast, the reciprocal genotype lacking *Akt1* and *Pten* in albumin-expressing cells (LiPtenA1), in which AKT2 remains active, developed fatty-like HCC nodules without iCCA component and bile duct ectasia of LiPten mice. Furthermore, LiPtenA1 mice failed to expand bile ducts and develop hepatomegaly under DDC-induced cholestatic liver injury, whereas LiPtenA2 livers with retained AKT1 signaling developed extensive bile duct ectasia. In LiPtenA2 livers with PCLD phenotype, cyst-lining cholangiocytes are the predominant parenchymal cells expressing PCNA and active AKT (p-S473), indicating PTEN loss and sustained AKT signaling in these cells. LiPtenA2 livers phenocopy human PCLD, in which cyst epithelial shows elevated levels of p-AKT (S473), p-mTOR (S2448), p-S6 (S240/244) and IGF-1 signaling; furthermore, PCK rat cholangiocytes are growth-inhibited by PI3K, mTORC1, or dual mTORC1/2 inhibitors, and sirolimus treatment in patients reduces polycystic liver volume^58–60^.

Interestingly, LiPtenA1 livers characterized by extensive steatosis exhibited induced inferred activity of MAPK9 (JNK2), which is activated due to metabolic stress and promotes hepatic steatosis and insulin resistance^61^. Notably, mice in which loss of JNK1 and JNK2 is driven through albumin or alpha-fetoprotein Cre, develop cysts and iCCAs^62,63^. One potential mechanism is that JNK loss relieves repression of the transcription factor PPARα to modulate ERK activation and proliferation in cholangiocytes^62^. Another proposed mechanism for PCLD development is through JNK1/2-loss induced activity of RIPK1, which is detected in the biliary epithelial cells lining bile ducts of patients with Caroli disease^63^. Thus, unique induction of JNK2 activity in LiPtenA1 mice may protect this model from cyst and iCCA development. Further work is needed to target deletion of *Akt1* to cholangiocytes of ChoPten mice to decipher its contributions to biliary expansion observed in this model.

Beyond the single-isoform-deleted models, combined liver-specific deletion of *Akt1* and *Akt2* accelerated tumor development in LiPten mice, consistent with rapid HCC reported after whole-body AKT2 loss was coupled with liver-specific AKT1 loss, which was attributed to FoxO1-dependent injury and IL-6/STAT3-driven compensatory proliferation^64^. Importantly, tumor development in LiPtenA1A2 mice requires *Pten* loss, as *Pten*-intact livers lacking both AKT1 and AKT2 (LiA1A2) were unaffected. These findings suggest that other effectors potentially dependent on phosphatidylinositol 3,4,5-trisphosphate availability, such as AKT3, could be driving LiPtenA1A2 phenotype. Furthermore, we detected p-AKT (S473) staining in membranes of hepatocytes of LiPtenA1A2 livers, with bulk liver tissue p-AKT (S473) levels similar to that of LiPten mice, raising a possibility of failed negative feedback loop that restrains insulin/IGF receptor signaling through mTORC1/S6K axis^65^.

In summary, our study demonstrates that PTEN restrains liver disease development through AKT1 and AKT2, with AKT2 serving as a broad metabolic kinase, and AKT1 driving development of bile duct ectasia and iCCA. We further show that simultaneous loss of both isoforms accelerates tumor development in *Pten*-deficient livers, providing a rationale for isoform-selective inhibition in PTEN deficiency-driven liver cancer.

**Supplemental figure 1. *AKT* isoform abundance in the liver and mutation profile in liver and biliary tract cancers.** A. Human liver single-cell RNA expression of *AKT1* (top), *AKT2* (middle), and *AKT3* (bottom). Color-coding reflects cell type class, with each consisting of cell types that have similar functional features. nCPM, normalized counts per million. Plots obtained from The Human Protein Atlas (www.proteinatlas.org accessed September 27, 2026). B. Liver and biliary tract cancer samples were obtained from 23 studies for a total of 6,044 samples from 5,892 patients and analyzed for mutations in *AKT1* (top) *AKT2* (middle), and *AKT3* (bottom). VUS, variant of unknown significance. Data derived and plots modified from cBioPortal (accessed June 24, 2026).

**Supplemental figure 2. *Akt2* deficiency inhibits self-renewal and sensitizes hepatocytes to anticancer treatment.** A. Representative microscopic images (left) and immunoblotting for AKT1 and AKT2 levels (right) of immortalized mouse hepatocytes deficient in AKT1 or AKT2. B. Representative images of spheres (left) and sphere counts (right) in *Akt1^-/-^* and *Akt2^-/-^* hepatocytes. C. *Akt1^-/-^* and *Akt2^-/-^* hepatocyte cell viability under sorafenib treatment at indicated concentrations assessed by cell counts. D. *Akt1^-/-^* and *Akt2^-/-^* hepatocyte cell viability assessed by cell counts at indicated time points after seeding (left) and MTT assay (right).

**Supplementary figure 3. In *Pten*-intact livers, AKT2 loss rewires hepatic metabolism, while AKT1 loss is dispensable.** A. Principal component analysis (PCA) of liver proteomes from 6- and 12-month-old control, LiA1 and LiA2 mice. B. Number of differentially expressed proteins (DEPs; |log2FC| ≥ 0.5, FDR < 0.05) in LiA1 and LiA2 livers relative to controls. C. Volcano plots depicting DEPs in LiA1 mice relative to controls at 6 (left) and 12 (right) months of age. D, E. DEPs in LiA2 mice compared to control mice at 6 (D) and 12 (E) months of age presented as volcano plots (left) or functional enrichment analysis (right). All enrichment analyses (D and E) used the KEGG and WikiPathways databases.

**Supplementary figure 4. AKT1 and AKT2 loss in LiPten mice produce shared and unique kinase profiles.** Bar graphs representing kinase activities inferred by KSEA from phosphosite changes in 6-month-old (left) and 12-month-old (right) livers from LiPten vs. control (A), LiPten vs. LiPtenA1 (B), and LiPten vs. LiPtenA2 (C) mice.

**Supplementary figure 5. Relative to AKT1 loss, deletion of *Akt2* produces a great impact on *Pten*-intact liver phosphoproteome.** A. Principal component analysis (PCA) of liver phosphoproteomes from 6- and 12-month-old control, LiA1, and LiA2 mice. B. Number of differentially expressed phosphorylation sites (|log2FC| ≥ 0.5, FDR < 0.05) in LiA1 and LiA2 mice relative to controls. C. Heatmap of inferred kinase activities from KSEA of phosphosite changes in control, LiA1 and LiA2 6-month-old livers. D. Heatmap of inferred kinase activities from KSEA of phosphosite changes in control, LiA1 and LiA2 12-month-old livers. E. Bar graph representing inferred kinase activities in 6-month-old (left) and 12-month-old (right) livers from LiA1 vs. control mice. F. Bar graph representing inferred kinase activities in 6-month-old (left) and 12-month-old (right) livers from LiA2 vs. control mice.

