## Supplementary figures and images for "Distinct Roles of AKT1 and AKT2 in Liver Tumorigenesis Driven by PTEN loss"

### Supplemental File

#### Sup. Fig. 1

**A**

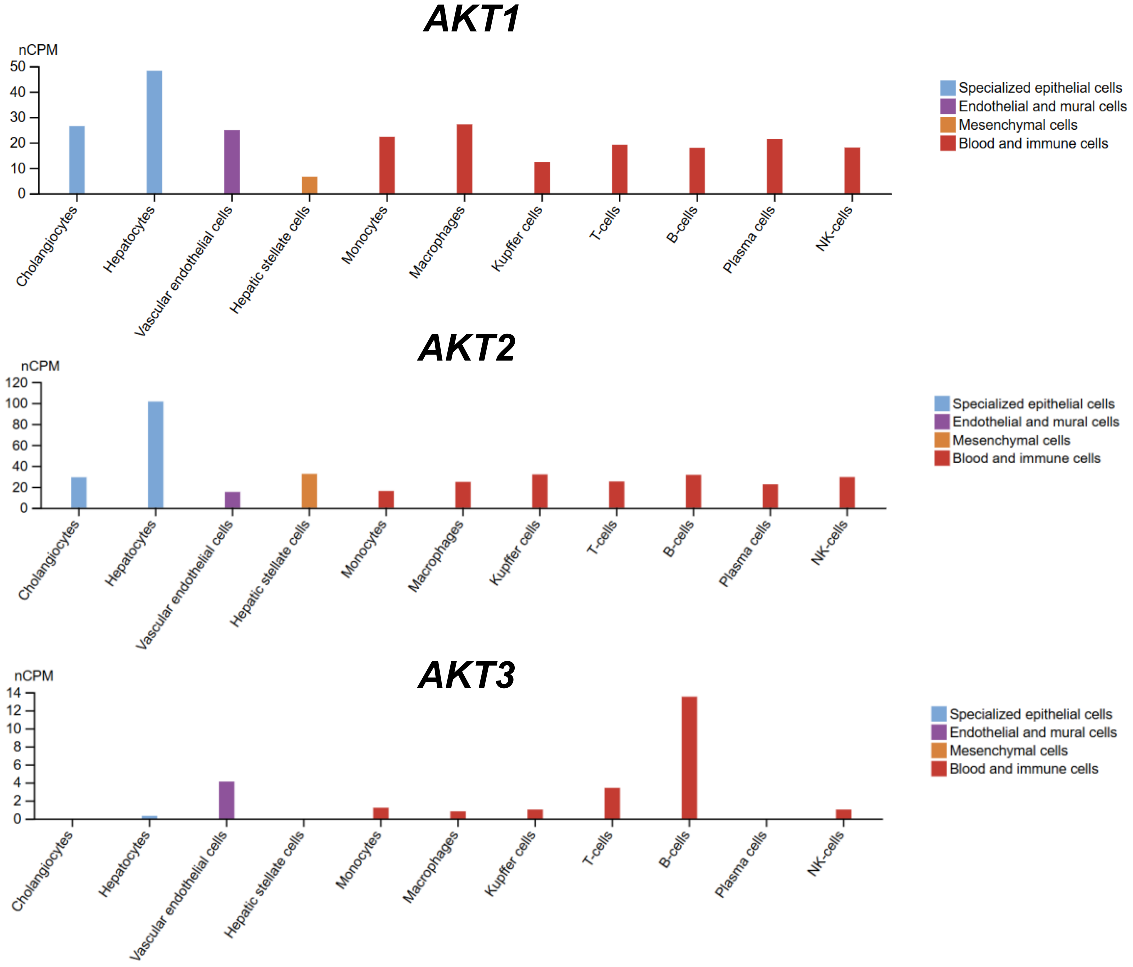

AKT1
nCPM
50
40
30
20
10
0
Cholangiocytes
Hepatocytes
Vascular endothelial cells
Hepatic stellate cells
Monocytes
Macrophages
Kupffer cells
T-cells
B-cells
Plasma cells
NK-cells
Specialized epithelial cells
Endothelial and mural cells
Mesenchymal cells
Blood and immune cells
AKT2
nCPM
120
100
80
60
40
20
0
Cholangiocytes
Hepatocytes
Vascular endothelial cells
Hepatic stellate cells
Monocytes
Macrophages
Kupffer cells
T-cells
B-cells
Plasma cells
NK-cells
Specialized epithelial cells
Endothelial and mural cells
Mesenchymal cells
Blood and immune cells
AKT3
nCPM
14
12
10
8
6
4
2
0
Cholangiocytes
Hepatocytes
Vascular endothelial cells
Hepatic stellate cells
Monocytes
Macrophages
Kupffer cells
T-cells
B-cells
Plasma cells
NK-cells
Specialized epithelial cells
Endothelial and mural cells
Mesenchymal cells
Blood and immune cells


**B**

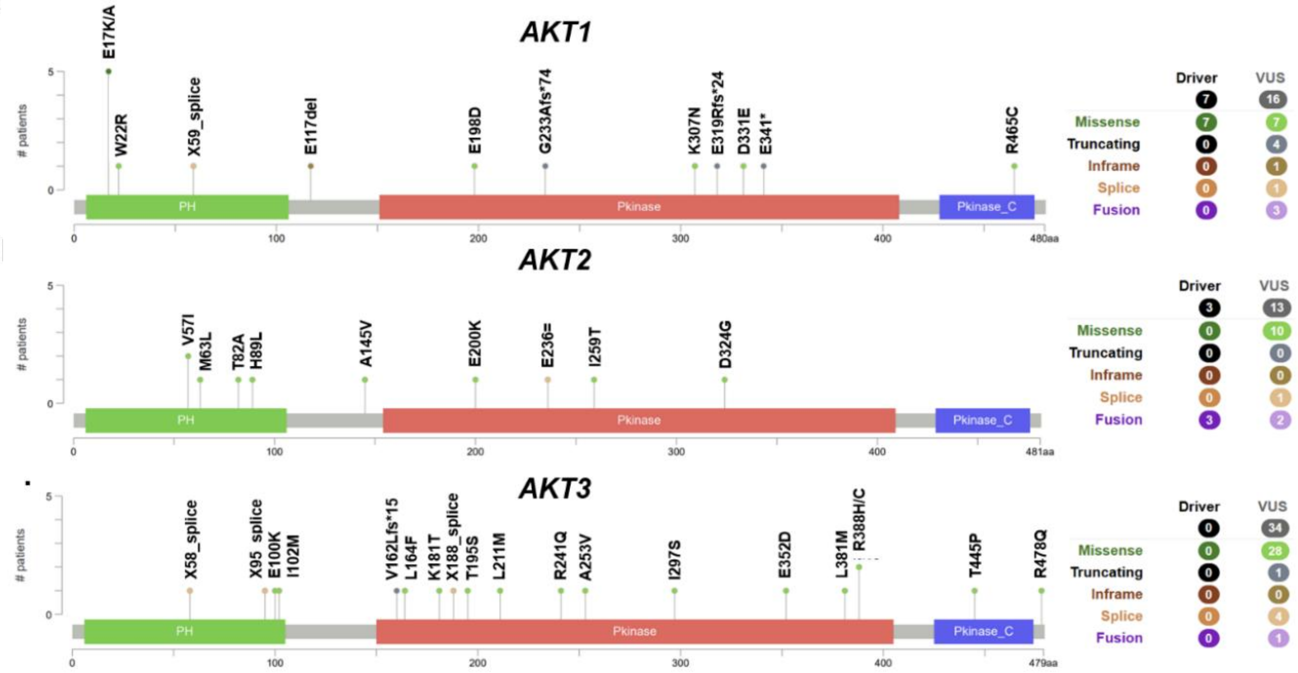

AKT1
#### patients
5
0
E17K/A
W22R
X59_splice
E117del
E198D
G233Afs*74
K307N
E319Rfs*24
D331E
E341*
R465C
PH
Pkinase
Pkinase_C
0 100 200 300 400 480aa
Driver VUS
7 16
Missense 7 7
Truncating 0 4
Inframe 0 1
Splice 0 1
Fusion 0 3
AKT2
#### patients
5
0
V57I
M63L
T82A
H89L
A145V
E200K
E236=
I259T
D324G
PH
Pkinase
Pkinase_C
0 100 200 300 400 481aa
Driver VUS
3 13
Missense 0 10
Truncating 0 0
Inframe 0 0
Splice 0 1
Fusion 3 2
AKT3
#### patients
5
0
X58_splice
X95 splice
E100K
I102M
V162Lfs*15
L164F
K181T
X188_splice
T195S
L211M
R241Q
A253V
I297S
E352D
L381M
R388H/C
T445P
R478Q
PH
Pkinase
Pkinase_C
0 100 200 300 400 479aa
Driver VUS
0 34
Missense 0 28
Truncating 0 1
Inframe 0 0
Splice 0 4
Fusion 0 1

#### Sup. Fig. 2

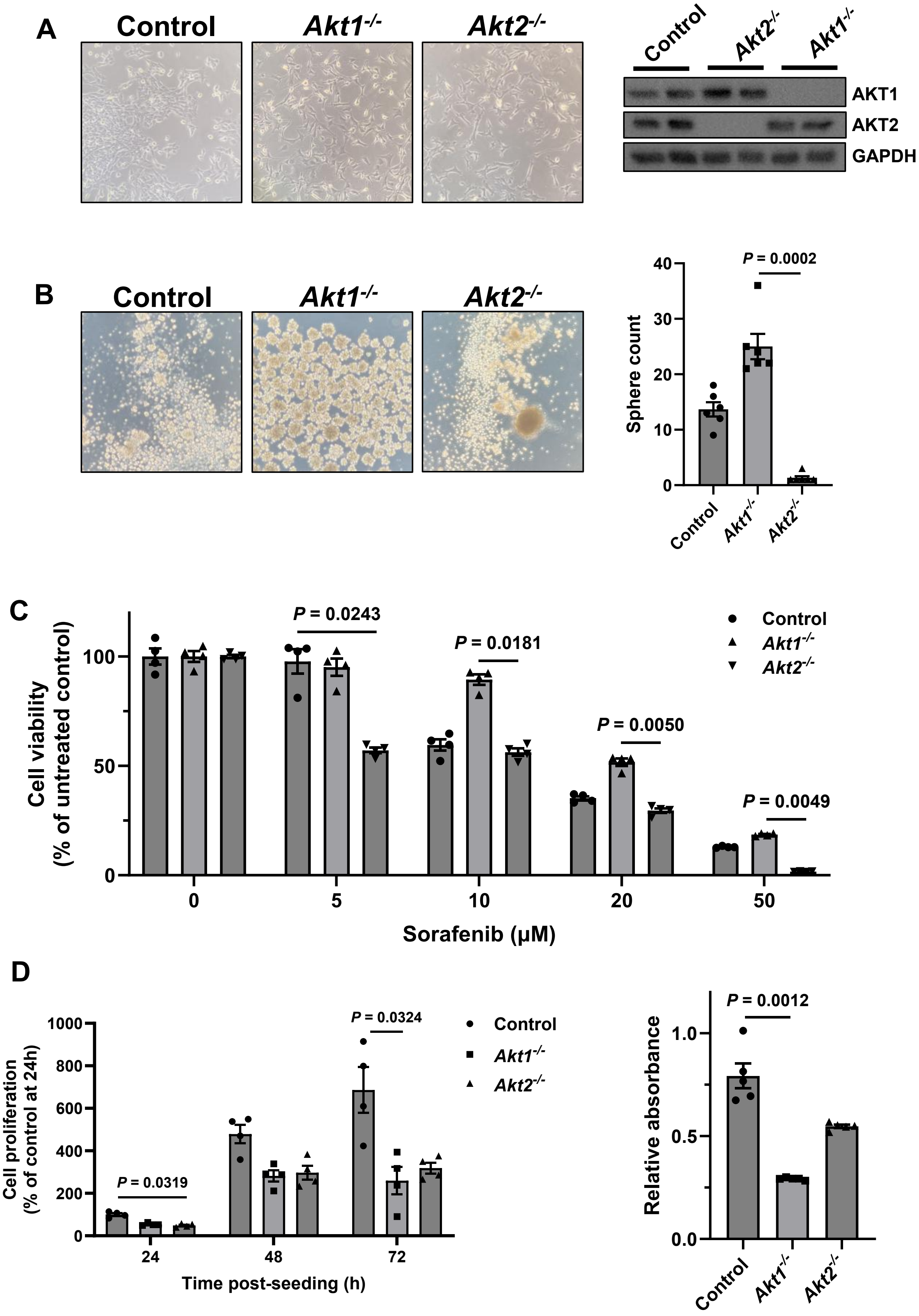


A
Control
$Akt1^{-/-}$
$Akt2^{-/-}$
Control
$Akt2^{-/-}$
$Akt1^{-/-}$
AKT1
AKT2
GAPDH
B
Control
$Akt1^{-/-}$
$Akt2^{-/-}$
Sphere count
40
30
20
10
0
$P = 0.0002$
Control
$Akt1^{-/-}$
$Akt2^{-/-}$
C
Cell viability (% of untreated control)
100
50
0
$P = 0.0243$
$P = 0.0181$
$P = 0.0050$
$P = 0.0049$
Control
$Akt1^{-/-}$
$Akt2^{-/-}$
0
5
10
20
50
Sorafenib (µM)
D
Cell proliferation (% of control at 24h)
1000
800
600
400
200
0
$P = 0.0319$
$P = 0.0324$
Control
$Akt1^{-/-}$
$Akt2^{-/-}$
24
48
72
Time post-seeding (h)
Relative absorbance
1.0
0.5
0.0
$P = 0.0012$
Control
$Akt1^{-/-}$
$Akt2^{-/-}$

#### Sup. Fig. 3

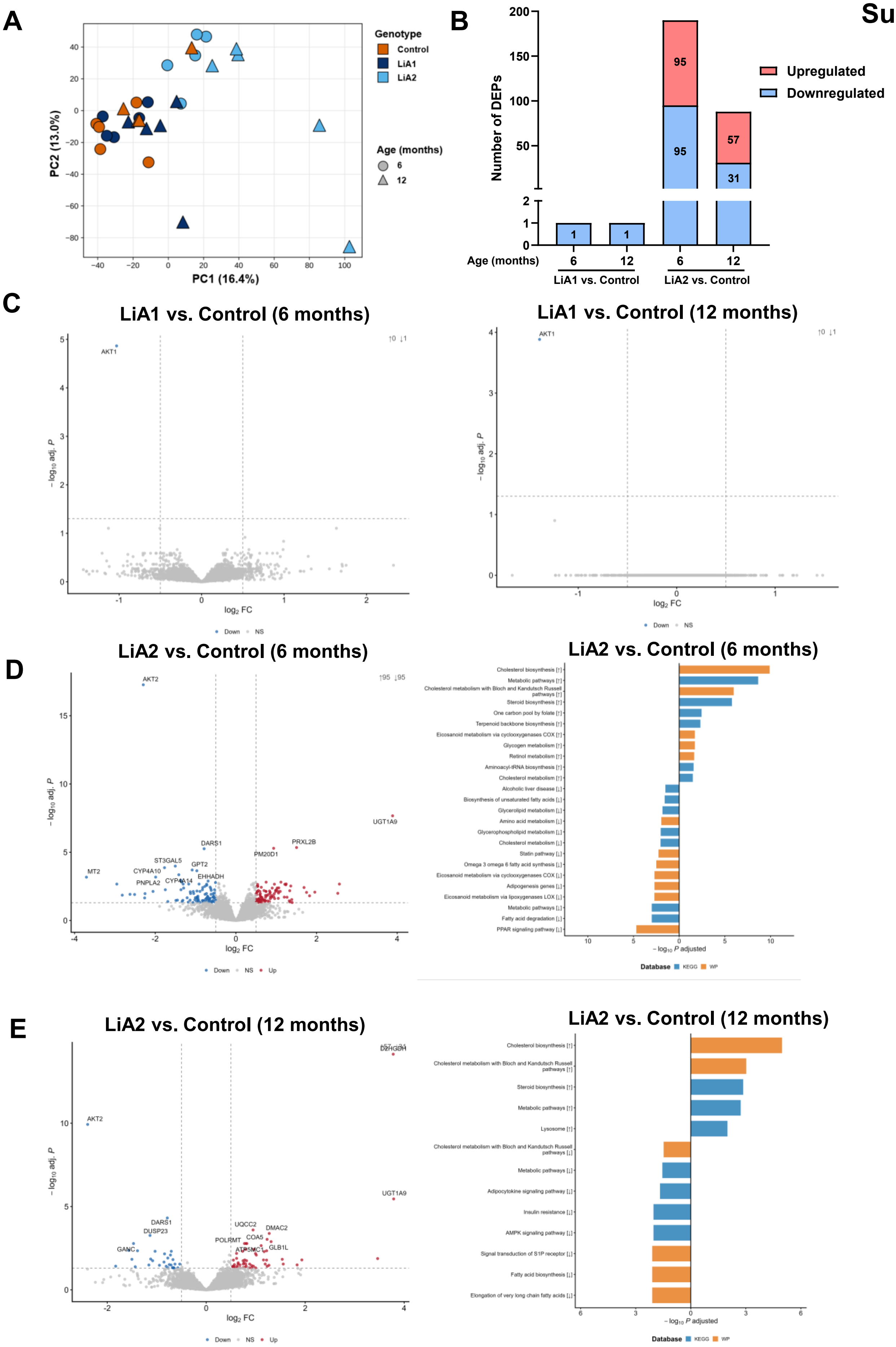

A
PC2 (13.0%)
40
20
0
−20
−40
−60
−80
−40
−20
0
20
40
60
80
100
PC1 (16.4%)
Genotype
Control
LiA1
LiA2
Age (months)
6
12
B
Number of DEPs
200
150
100
50
2
1
0
1
1
95
95
57
31
Upregulated
Downregulated
Age (months)
6
12
6
12
LiA1 vs. Control
LiA2 vs. Control
C
LiA1 vs. Control (6 months)
↑0 ↓1
AKT1
$-\log_{10}$ adj. *P*
5
4
3
2
1
0
-1
0
1
2
$\log_2$ FC
Down
NS
LiA1 vs. Control (12 months)
↑0 ↓1
AKT1
$-\log_{10}$ adj. *P*
4
3
2
1
0
-1
0
1
$\log_2$ FC
Down
NS
D
LiA2 vs. Control (6 months)
↑95 ↓95
AKT2
UGT1A9
DARS1
PRXL2B
PM20D1
ST3GAL5
GPT2
MT2
CYP4A10
EHHADH
PNPLA2
CYP4A14
$-\log_{10}$ adj. *P*
15
10
5
0
-4
-2
0
2
4
$\log_2$ FC
Down
NS
Up
LiA2 vs. Control (6 months)
Cholesterol biosynthesis [↑]
Metabolic pathways [↑]
Cholesterol metabolism with Bloch and Kandutsch Russell pathways [↑]
Steroid biosynthesis [↑]
One carbon pool by folate [↑]
Terpenoid backbone biosynthesis [↑]
Eicosanoid metabolism via cyclooxygenases COX [↑]
Glycogen metabolism [↑]
Retinol metabolism [↑]
Aminoacyl-tRNA biosynthesis [↑]
Cholesterol metabolism [↑]
Alcoholic liver disease [↓]
Biosynthesis of unsaturated fatty acids [↓]
Glycerolipid metabolism [↓]
Amino acid metabolism [↓]
Glycerophospholipid metabolism [↓]
Cholesterol metabolism [↓]
Statin pathway [↓]
Omega 3 omega 6 fatty acid synthesis [↓]
Eicosanoid metabolism via cyclooxygenases COX [↓]
Adipogenesis genes [↓]
Eicosanoid metabolism via lipoxygenases LOX [↓]
Metabolic pathways [↓]
Fatty acid degradation [↓]
PPAR signaling pathway [↓]
10
5
0
5
10
$-\log_{10}$ *P* adjusted
Database
KEGG
WP
E
LiA2 vs. Control (12 months)
↑57 ↓31
D2HGDH
AKT2
UGT1A9
DARS1
DUSP23
GANC
UQCC2
DMAC2
COA5
POLRMT
ATP5MC1
GLB1L
$-\log_{10}$ adj. *P*
10
5
0
-2
0
2
4
$\log_2$ FC
Down
NS
Up
LiA2 vs. Control (12 months)
Cholesterol biosynthesis [↑]
Cholesterol metabolism with Bloch and Kandutsch Russell pathways [↑]
Steroid biosynthesis [↑]
Metabolic pathways [↑]
Lysosome [↑]
Cholesterol metabolism with Bloch and Kandutsch Russell pathways [↓]
Metabolic pathways [↓]
Adipocytokine signaling pathway [↓]
Insulin resistance [↓]
AMPK signaling pathway [↓]
Signal transduction of S1P receptor [↓]
Fatty acid biosynthesis [↓]
Elongation of very long chain fatty acids [↓]
6
3
0
3
6
$-\log_{10}$ *P* adjusted
Database
KEGG
WP

#### Sup. Fig. 4

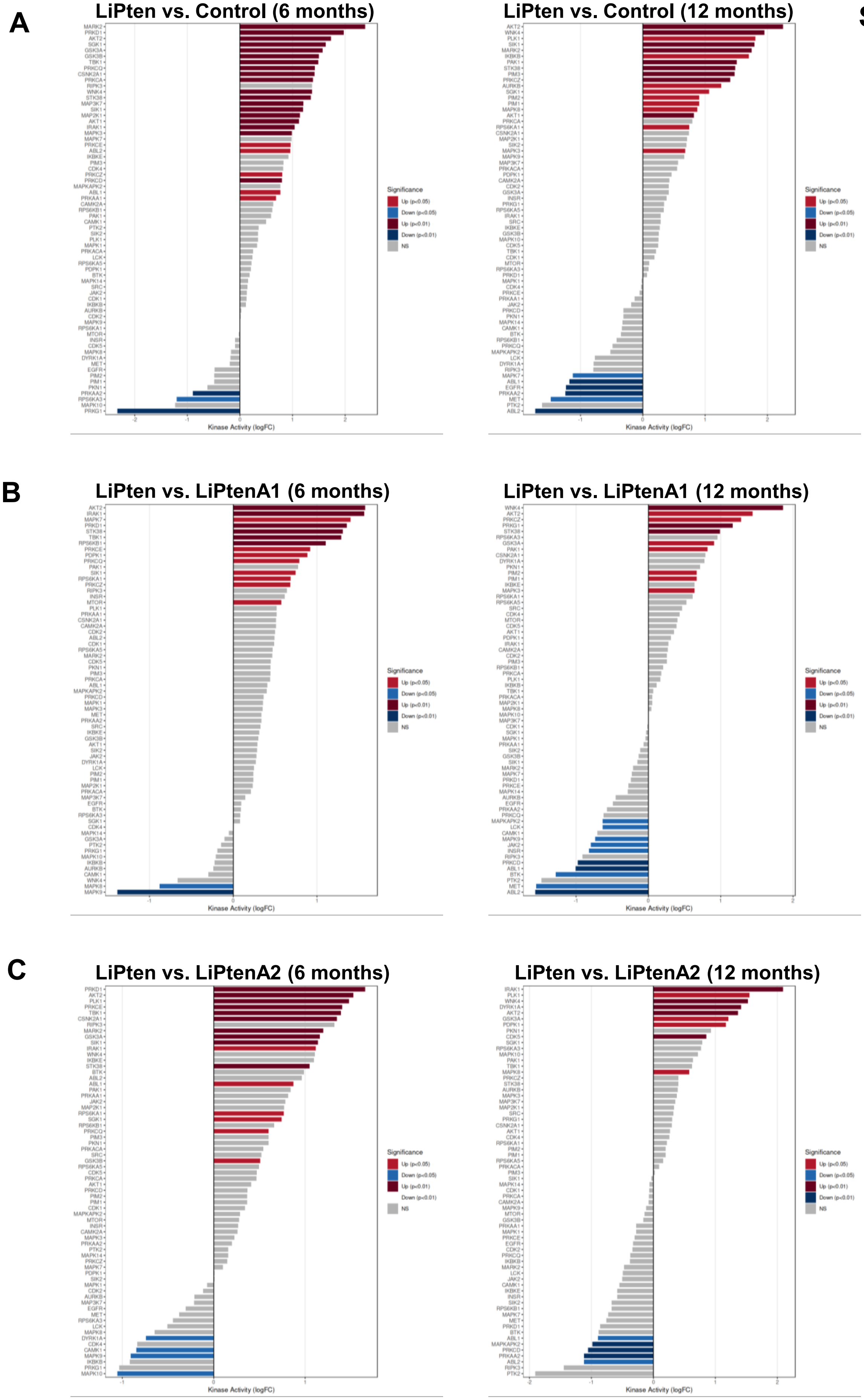

A
LiPten vs. Control (6 months)
MARK2
PRKD1
AKT2
SGK1
GSK3A
GSK3B
TBK1
PRKCQ
CSNK2A1
PRKCA
RIPK3
WNK4
STK38
MAP3K7
SIK1
MAP2K1
AKT1
IRAK1
MAPK3
MAPK7
PRKCE
ABL2
IKBKE
PIM3
CDK4
PRKCZ
PRKCD
MAPKAPK2
ABL1
PRKAA1
CAMK2A
RPS6KB1
PAK1
CAMK1
PTK2
SIK2
PLK1
MAPK1
PRKACA
LCK
RPS6KA5
PDPK1
BTK
MAPK14
SRC
JAK2
CDK1
IKBKB
AURKB
CDK2
MAPK9
RPS6KA1
MTOR
INSR
CDK5
MAPK8
DYRK1A
MET
EGFR
PIM2
PIM1
PKN1
PRKAA2
RPS6KA3
MAPK10
PRKG1
-2 -1 0 1 2
Kinase Activity (logFC)
Significance
Up (p<0.05)
Down (p<0.05)
Up (p<0.01)
Down (p<0.01)
NS
LiPten vs. Control (12 months)
AKT2
WNK4
PLK1
SIK1
MARK2
IKBKB
PAK1
STK38
PIM3
PRKCZ
AURKB
SGK1
PIM2
PIM1
MAPK8
AKT1
PRKCA
RPS6KA1
CSNK2A1
MAP2K1
SIK2
MAPK3
MAPK9
MAP3K7
PRKACA
PDPK1
CAMK2A
CDK2
GSK3A
INSR
PRKG1
RPS6KA5
IRAK1
SRC
IKBKE
GSK3B
MAPK10
CDK5
TBK1
CDK1
MTOR
RPS6KA3
PRKD1
MAPK1
CDK4
PRKCE
PRKAA1
JAK2
PRKCD
PKN1
MAPK14
CAMK1
BTK
RPS6KB1
PRKCQ
MAPKAPK2
LCK
DYRK1A
RIPK3
MAPK7
ABL1
EGFR
PRKAA2
MET
PTK2
ABL2
-1 0 1 2
Kinase Activity (logFC)
Significance
Up (p<0.05)
Down (p<0.05)
Up (p<0.01)
Down (p<0.01)
NS
B
LiPten vs. LiPtenA1 (6 months)
AKT2
IRAK1
MAPK7
PRKD1
STK38
TBK1
RPS6KB1
PRKCE
PDPK1
PRKCQ
PAK1
SIK1
RPS6KA1
PRKCZ
RIPK3
INSR
MTOR
PLK1
PRKAA1
CSNK2A1
CAMK2A
CDK2
ABL2
CDK1
RPS6KA5
MARK2
CDK5
PKN1
PIM3
PRKCA
ABL1
MAPKAPK2
PRKCD
MAPK1
MAPK3
MET
PRKAA2
SRC
IKBKE
GSK3B
AKT1
SIK2
JAK2
DYRK1A
LCK
PIM2
PIM1
MAP2K1
PRKACA
MAP3K7
EGFR
BTK
RPS6KA3
SGK1
CDK4
MAPK14
GSK3A
PTK2
PRKG1
MAPK10
IKBKB
AURKB
CAMK1
WNK4
MAPK8
MAPK9
-1 0 1
Kinase Activity (logFC)
Significance
Up (p<0.05)
Down (p<0.05)
Up (p<0.01)
Down (p<0.01)
NS
LiPten vs. LiPtenA1 (12 months)
WNK4
AKT2
PRKCZ
PRKG1
STK38
RPS6KA3
GSK3A
PAK1
CSNK2A1
DYRK1A
PKN1
PIM2
PIM1
IKBKE
MAPK3
RPS6KA1
RPS6KA5
SRC
CDK4
MTOR
CDK5
AKT1
PDPK1
IRAK1
CAMK2A
CDK2
PIM3
RPS6KB1
PRKCA
PLK1
IKBKB
TBK1
PRKACA
MAP2K1
MAPK8
MAPK10
MAP3K7
CDK1
SGK1
MAPK1
PRKAA1
SIK2
GSK3B
SIK1
MARK2
MAPK7
PRKD1
PRKCE
MAPK14
AURKB
EGFR
PRKAA2
PRKCQ
MAPKAPK2
LCK
CAMK1
MAPK9
JAK2
INSR
RIPK3
PRKCD
ABL1
BTK
PTK2
MET
ABL2
-1 0 1 2
Kinase Activity (logFC)
Significance
Up (p<0.05)
Down (p<0.05)
Up (p<0.01)
Down (p<0.01)
NS
C
LiPten vs. LiPtenA2 (6 months)
PRKD1
AKT2
PLK1
PRKCE
TBK1
CSNK2A1
RIPK3
MARK2
GSK3A
SIK1
IRAK1
WNK4
IKBKE
STK38
BTK
ABL2
ABL1
PAK1
PRKAA1
JAK2
MAP2K1
RPS6KA1
SGK1
RPS6KB1
PRKCQ
PIM3
PKN1
PRKACA
SRC
GSK3B
RPS6KA5
CDK5
PRKCA
AKT1
PRKCD
PIM2
PIM1
CDK1
MAPKAPK2
MTOR
INSR
CAMK2A
MAPK3
PRKAA2
PTK2
MAPK14
PRKCZ
MAPK7
PDPK1
SIK2
MAPK1
CDK2
AURKB
MAP3K7
EGFR
MET
RPS6KA3
LCK
MAPK8
DYRK1A
CDK4
CAMK1
MAPK9
IKBKB
PRKG1
MAPK10
-1 0 1
Kinase Activity (logFC)
Significance
Up (p<0.05)
Down (p<0.05)
Up (p<0.01)
Down (p<0.01)
NS
LiPten vs. LiPtenA2 (12 months)
IRAK1
PLK1
WNK4
DYRK1A
AKT2
GSK3A
PDPK1
PKN1
CDK5
SGK1
RPS6KA3
MAPK10
PAK1
TBK1
MAPK8
PRKCZ
STK38
AURKB
MAPK3
MAP3K7
MAP2K1
SRC
PRKG1
CSNK2A1
AKT1
CDK4
RPS6KA1
PIM2
PIM1
RPS6KA5
PRKACA
PIM3
SIK1
MAPK14
CDK1
PRKCA
CAMK2A
MAPK9
MTOR
GSK3B
PRKAA1
MAPK1
PRKCE
EGFR
CDK2
PRKCQ
IKBKB
MARK2
LCK
JAK2
CAMK1
IKBKE
INSR
SIK2
RPS6KB1
MAPK7
MET
PRKD1
BTK
ABL1
MAPKAPK2
PRKCD
PRKAA2
ABL2
RIPK3
PTK2
-2 -1 0 1 2
Kinase Activity (logFC)
Significance
Up (p<0.05)
Down (p<0.05)
Up (p<0.01)
Down (p<0.01)
NS

#### Sup. Fig. 5

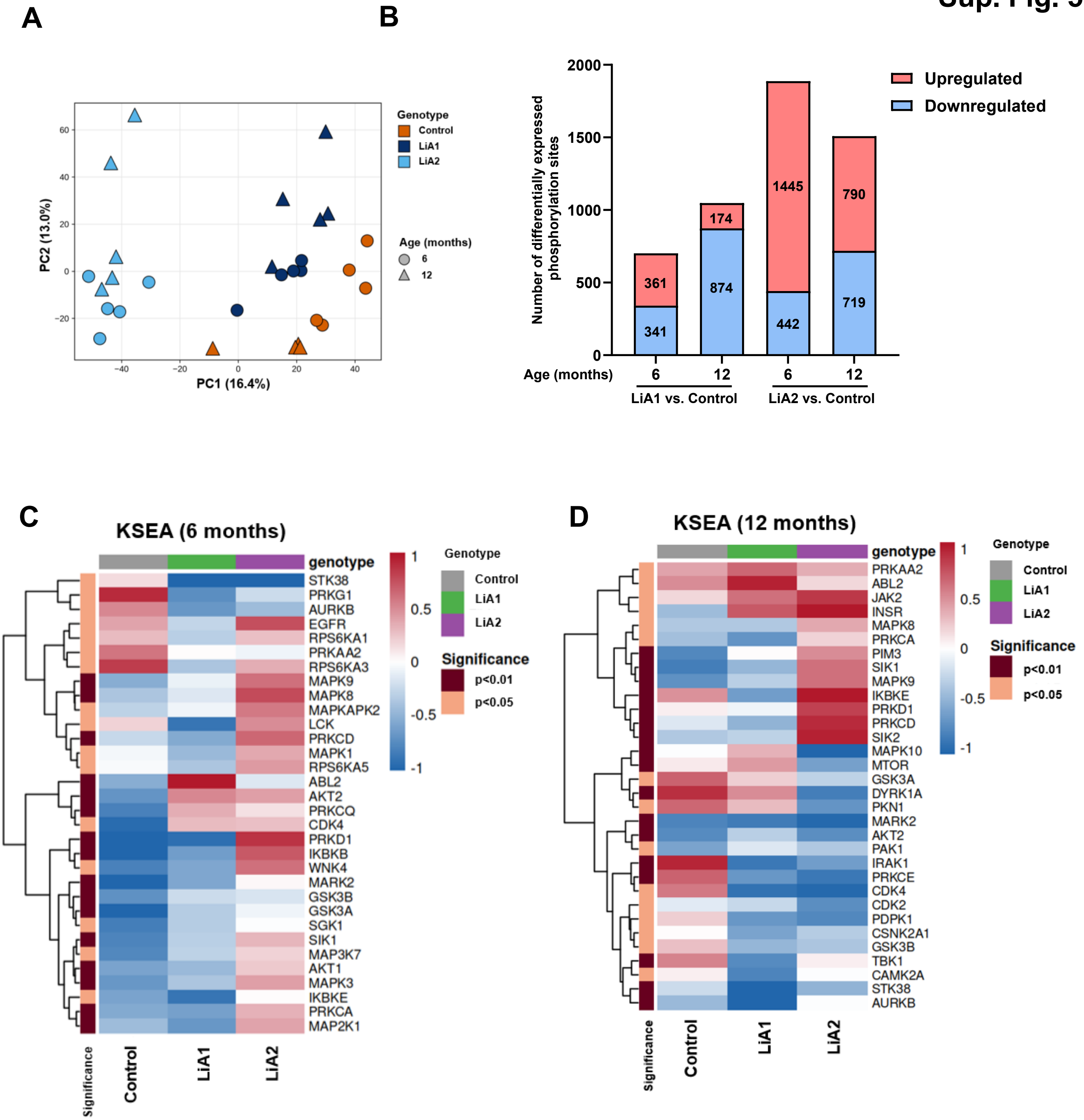

A
PC2 (13.0%)
60
40
20
0
−20
−40
−20
0
20
40
PC1 (16.4%)
Genotype
Control
LiA1
LiA2
Age (months)
6
12

B
Number of differentially expressed phosphorylation sites
2000
1500
1000
500
0
361
341
174
874
1445
442
790
719
Age (months)
6
12
6
12
LiA1 vs. Control
LiA2 vs. Control
Upregulated
Downregulated

C
KSEA (6 months)
genotype
STK38
PRKG1
AURKB
EGFR
RPS6KA1
PRKAA2
RPS6KA3
MAPK9
MAPK8
MAPKAPK2
LCK
PRKCD
MAPK1
RPS6KA5
ABL2
AKT2
PRKCQ
CDK4
PRKD1
IKBKB
WNK4
MARK2
GSK3B
GSK3A
SGK1
SIK1
MAP3K7
AKT1
MAPK3
IKBKE
PRKCA
MAP2K1
Significance
Control
LiA1
LiA2
1
0.5
0
-0.5
-1
Genotype
Control
LiA1
LiA2
Significance
p<0.01
p<0.05

D
KSEA (12 months)
genotype
PRKAA2
ABL2
JAK2
INSR
MAPK8
PRKCA
PIM3
SIK1
MAPK9
IKBKE
PRKD1
PRKCD
SIK2
MAPK10
MTOR
GSK3A
DYRK1A
PKN1
MARK2
AKT2
PAK1
IRAK1
PRKCE
CDK4
CDK2
PDPK1
CSNK2A1
GSK3B
TBK1
CAMK2A
STK38
AURKB
Significance
Control
LiA1
LiA2
1
0.5
0
-0.5
-1
Genotype
Control
LiA1
LiA2
Significance
p<0.01
p<0.05

**E**

**LiA1 vs. Control (6 months)**

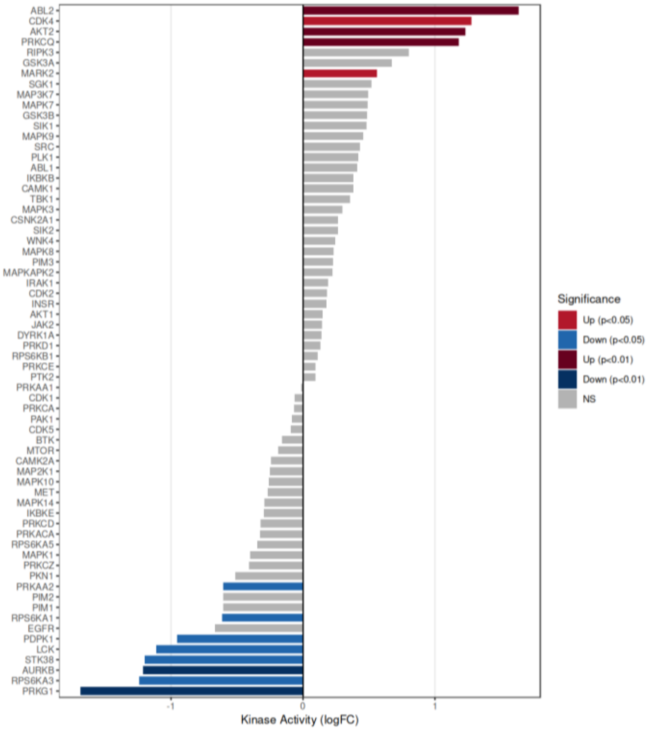



**LiA1 vs. Control (12 months)**

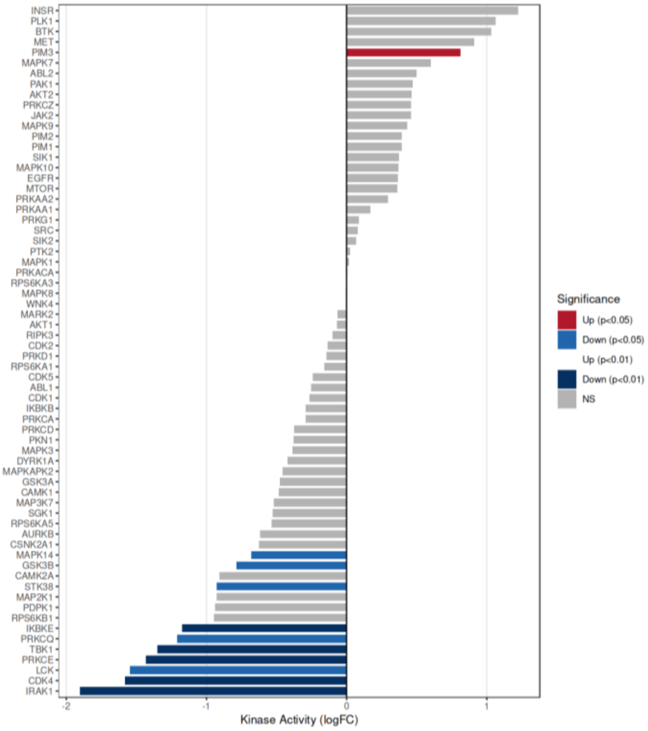



**F**

**LiA2 vs. Control (6 months)**

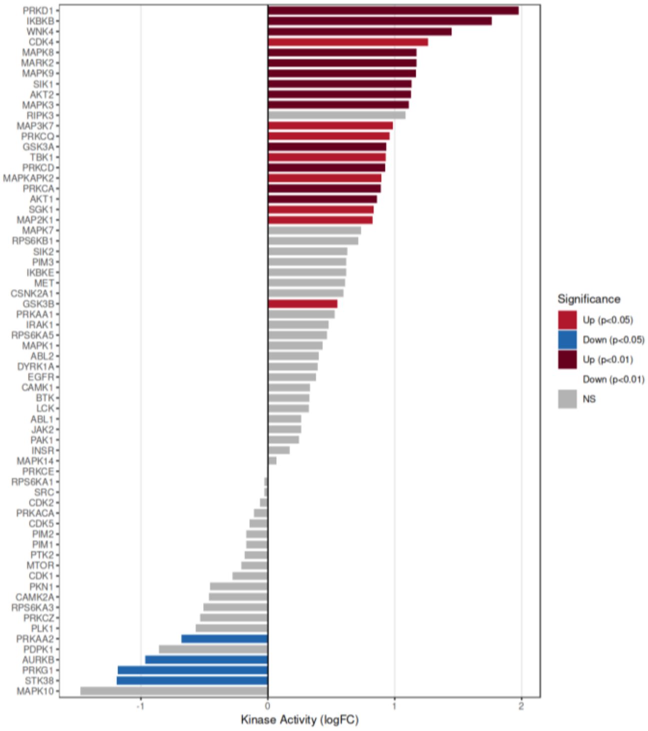



**LiA2 vs. Control (12 months)**

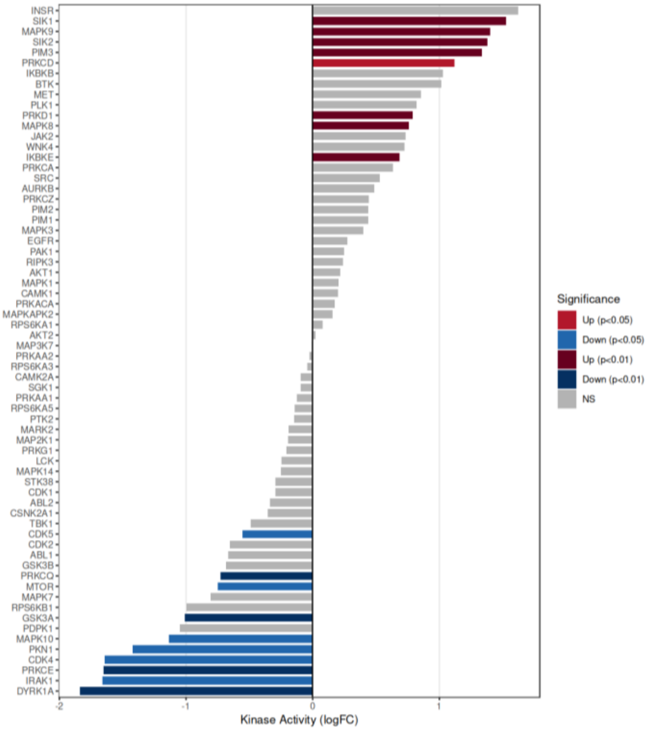
